# An early cytokinin-abscisic acid balance shapes the pericarp response to ethylene during tomato ripening

**DOI:** 10.64898/2026.12.03.771031

**Authors:** Oleg Gurevich, Alexandra Keren-Keiserman, Eric Nicholson, Quoc V. Bui, Felix Shaya, Adi Faigenboim, Iben Sørensen, Roman Mokrushov, Mira Carmeli-Weissberg, Jocelyn K. C. Rose, Alexander Goldshmidt

**Author notes:** **Author contributions:** O.G., J.K.C.R., and A.G. designed research; O.G., A.K.-K., E.N., Q.V.B., I.S., R.M., F.S., and M.C.-W. performed research; O.G., A.K.-K., E.N., Q.V.B., I.S., R.M., and A.F. analyzed data; and O.G., J.K.C.R., and A.G. wrote the paper. **Competing interest statement:** The authors declare no competing interests.

## Abstract

Fruit ripening is a complex developmental process of major agricultural importance, tightly regulated by hormonal interactions. In climacteric fruits such as tomato, ethylene promotes ripening only after developmental competence is acquired. However, how this competence is temporally defined remains poorly understood. Here we show that cytokinin activity in immature fruits from 10 to 40 days after anthesis determines the rate and uniformity of ripening. Manipulating cytokinin levels during this period alters ripening progression, including pigmentation and firmness, and affects pericarp anatomy, while having little effect on ethylene production. Nevertheless, cytokinin alters the spatial and temporal progression of ethylene-driven responses in the pericarp. We further show that increasing cytokinin levels are accompanied by reduced abscisic acid (ABA) accumulation and lower expression of ABA biosynthetic genes, and that exogenous ABA partially restores heterogeneous pigmentation in fruits with elevated cytokinin. Together, these findings suggest that transient cytokinin-abscisic acid interactions during the immature stages of fruit development contribute to ripening competence by shaping subsequent ethylene responsiveness.

**Significance Statement:** Ripening determines the nutritional quality and shelf life of fleshy fruits, and in tomato it is triggered by the hormone ethylene. Yet ethylene can act only once fruit tissues have become competent to respond, and how this competence arises is unclear. We show that the balance between two other hormones, cytokinin and abscisic acid, during early fruit growth shapes how the fruit wall later responds to ethylene. Elevated cytokinin did not reduce ethylene production, but it reduced the response of cell files in the pericarp to the ethylene signal, causing uneven ripening that treatment with abscisic acid partially corrected. These findings identify an early developmental window that helps set ripening competence and point to new targets for improving fruit quality.

---

Fruits are a defining feature of angiosperms and constitute a primary source of nutrition for humans and animals, conferring substantial agricultural and economic importance. Broadly, fruits can be classified into dry and fleshy types, exemplified by cereal grains such as maize (*Zea mays*) and rice (*Oryza sativa*), and fleshy fruits such as tomato (*Solanum lycopersicum*) and pepper (*Capsicum annuum*) (1, 2). A key distinction between these groups lies in their developmental and maturation programs: fleshy fruits typically undergo extensive cell division and expansion, accumulate water, and ultimately undergo a specialized maturation process known as ripening (2–4). Ripening involves coordinated changes in color, texture, and metabolism, including pigment accumulation and tissue softening (2, 4, 5).

Ripening can be divided into climacteric and non-climacteric types (6, 7). In climacteric fruits, such as tomato, ripening is associated with a surge in the gaseous hormone ethylene and is largely regulated by ethylene biosynthesis and its signaling pathways. Extensive studies in tomato have identified key components of ethylene production and perception, as well as downstream transcriptional regulators controlling ripening progression (6, 8–10). However, it is well established that ethylene signaling can promote ripening only when fruit tissues acquire developmental competence (11). The acquisition of this competence is strongly dependent on fruit age and is influenced by complex hormone-regulated, ethylene-independent genetic programs (12), yet the mechanisms by which it is established and regulated remain poorly understood.

Several hormones, including abscisic acid (ABA), auxin, gibberellins, and brassinosteroids, have been shown to modulate climacteric and non-climacteric ripening processes (6, 7, 12–14). However, the contribution of cytokinin (CK) to fruit maturation and ripening remains less clearly defined. CK has been linked to several aspects of fruit development, particularly fruit set and early tissue patterning (6, 15, 16). Ectopic application of CK to tomato floral buds induces parthenocarpic fruit development (17, 18) without affecting subsequent ripening (18). In contrast, ectopic expression of the bacterial CK biosynthetic gene *IPT* under the tomato pericarp promoter 2A11 did not promote parthenocarpy but delayed fruit ripening (19). More recently, CK downregulation in immature fruits was reported to affect both fruit anatomy and ripening dynamics (20, 21), further suggesting that CK activity during early fruit development can have lasting effects on ripening. Despite these observations, a coherent mechanistic understanding of CK function during ripening is still lacking.

In this study, we used a transactivation-based system (22) to manipulate CK levels at specific stages of tomato fruit development. By driving ectopic expression of a CK biosynthetic gene under promoters that are active either before or at the onset of ripening, we show that elevated CK during early fruit development delays and disrupts ripening, despite a normal surge in ethylene production. We further show that elevated CK levels are associated with reduced ABA accumulation in the pericarp, and that exogenous ABA application rescues the delayed and uneven ripening-induced pigmentation in CK-elevated fruits. Our findings identify an immature fruit developmental phase during which CK levels influence subsequent ripening behavior and suggest that a CK-ABA balance contributes to the establishment of developmental competence that enables ethylene-mediated ripening.

## Results

### Manipulation of fruit cytokinin levels during a 10-40 DAA developmental window affects ripening progression

Given that CK has been shown to influence various aspects of fruit development and ripening, we hypothesized that it might contribute to the establishment of competence for ethylene-induced ripening. To test this, we ectopically expressed the cytokinin biosynthetic gene *AtIPT7* (23) under either of two promoters, p2A11 and E8, which have distinctly different developmental activity patterns. The *p2A11* promoter (19, 24) is active in the tomato pericarp from 8 to 10 days after anthesis (DAA), coinciding with the transition from cell division to cell expansion, and remains active throughout ripening (24–26). In contrast, the *E8* promoter is activated at the onset of ripening, at the breaker (BR) stage (approximately 40 DAA), initially in placental and locular tissues, before expression expands across the pericarp as ripening progresses, and remains active throughout ripening (24, 25, 27, 28).

Visual assessment and quantification of the number of days required to reach the breaker (BR) and red ripe (RR) stages showed that *pE8>>AtIPT7* fruits ripened similarly to M82 controls (∼40 DAA for BR; ∼50 DAA for RR) and displayed comparable phenotypes (Fig. 1A and *SI Appendix*, Fig. S1 A–D). In contrast, *p2A11>>AtIPT7* fruits exhibited delayed pericarp pigmentation change, initiating only at 48-50 DAA (Fig. 1A). While locular and septum tissues of these fruits reached full red coloration by 60 DAA, pericarp pigmentation lagged by an additional 5-10 days and remained uneven, with fruits failing to achieve uniform coloration even after 70 DAA (*SI Appendix*, Fig. S1 A and B). To determine whether these phenotypes were consistent with spatial and temporal patterns of CK responses during fruit development, we introduced the fluorescent cytokinin-responsive reporter *TCSn:mNeonGreen-NLS* (TCS) (29) into M82 and each of the transgenic lines and monitored reporter activity during fruit development. In M82 ovaries at anthesis, we detected the TCS signal in placental veins. One day after pollination (1 DAA), signal intensity increased in placental veins and was also detected in ovules, and both domains remained labeled at 5 DAA (*SI Appendix*, Fig. S2). By 10 DAA, a weaker signal was detected in pericarp veins (Fig. 1B and *SI Appendix*, Fig. S2), after which it gradually declined and became undetectable by 40 DAA.

**Fig. 1.**
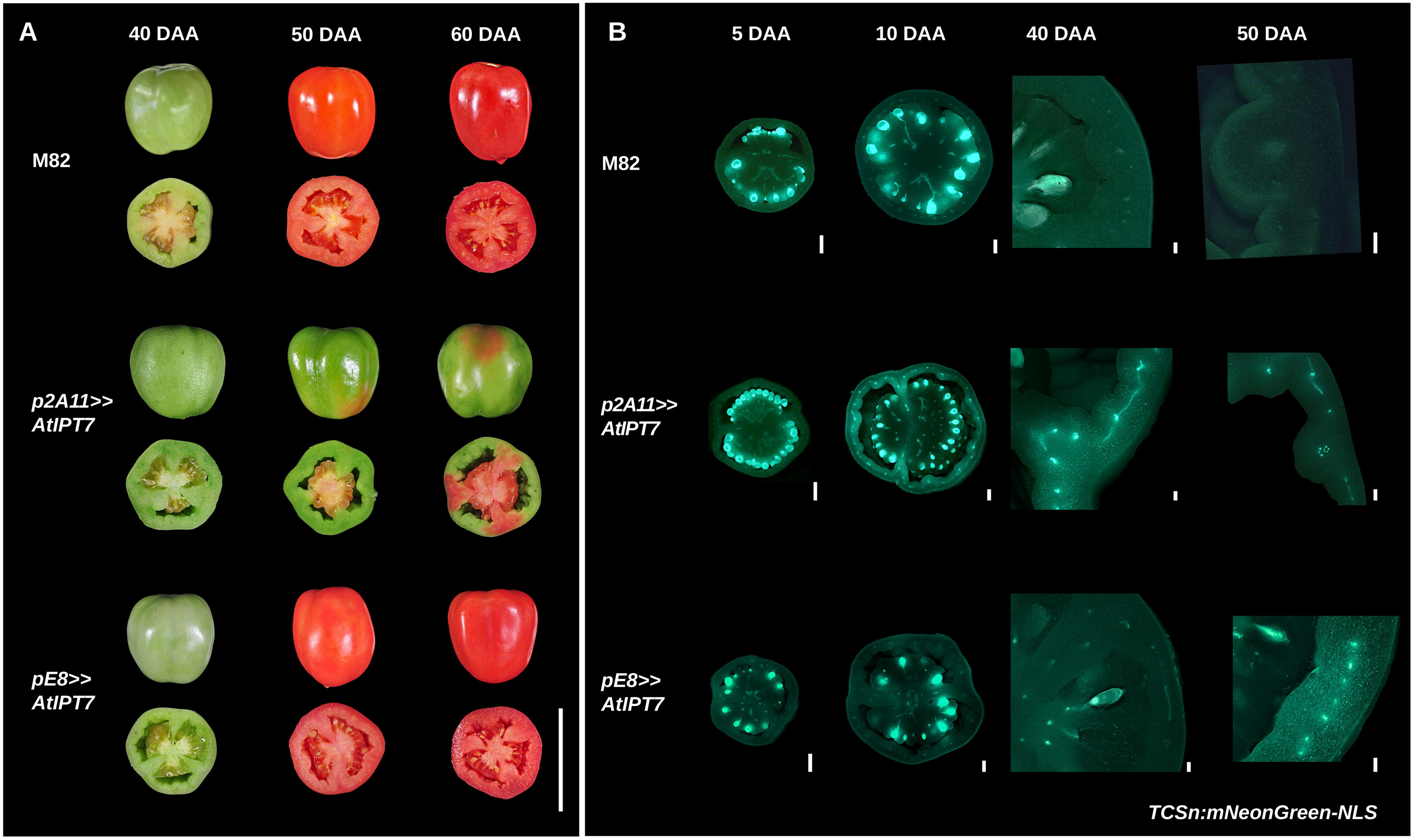
Cytokinin response dynamics and ripening progression in wild-type and cytokinin-modulated tomato fruits. (*A*) Representative whole fruits and equatorial sections of M82, *p2A11>>AtIPT7* and *pE8>>AtIPT7* harvested at the days after anthesis (DAA) indicated above each panel; bar = 6 cm. (*B*) Fluorescence images of equatorial fruit sections of M82, *p2A11>>AtIPT7* and *pE8>>AtIPT7* expressing the cytokinin response reporter *TCSn:mNeonGreen-NLS*, at the DAA indicated above each panel; bar = 1 mm. Images in (*B*) are a subset of those shown in *SI Appendix*, Fig. S2.

In *p2A11>>AtIPT7* fruits, early TCS patterns resembled those of M82; however, by 10 DAA, the signal expanded throughout the pericarp and septum and persisted until 40 DAA, later becoming restricted to pericarp veins. In contrast, *pE8>>AtIPT7* fruits displayed M82-like patterns until 35 DAA, followed by increased signal in pericarp veins at 40 DAA and strong, widespread signal by 50 DAA (Fig. 1B and *SI Appendix*, Fig. S2). These results indicate that *p2A11>>AtIPT7* and *pE8>>AtIPT7* alter CK responses at distinct developmental stages, consistent with their promoter activity profiles (25), and suggest that CK activity during the 10-40 DAA developmental window influences the subsequent ripening progression.

To test this hypothesis further, we generated tomato lines with reduced CK levels by expressing *AtCKX3*, which encodes a cytokinin-degrading enzyme, under the *p2A11* promoter (23, 26). Visual comparison of fruits from M82, *p2A11>>AtIPT7*, and *p2A11>>AtCKX3* plants revealed contrasting phenotypes. In *p2A11>>AtIPT7* fruits, pericarp pigmentation was uneven and notably delayed, whereas locular tissue pigmentation occurred at a similar time to M82 (Figs. 1A and 2A and *SI Appendix*, Fig. S1 A and B). In contrast, *p2A11>>AtCKX3* fruits exhibited more uniform and earlier pericarp pigmentation, reaching both the BR and RR stages several days before M82 (Fig. 2A and *SI Appendix*, Fig. S1 A and B).

**Fig. 2.**
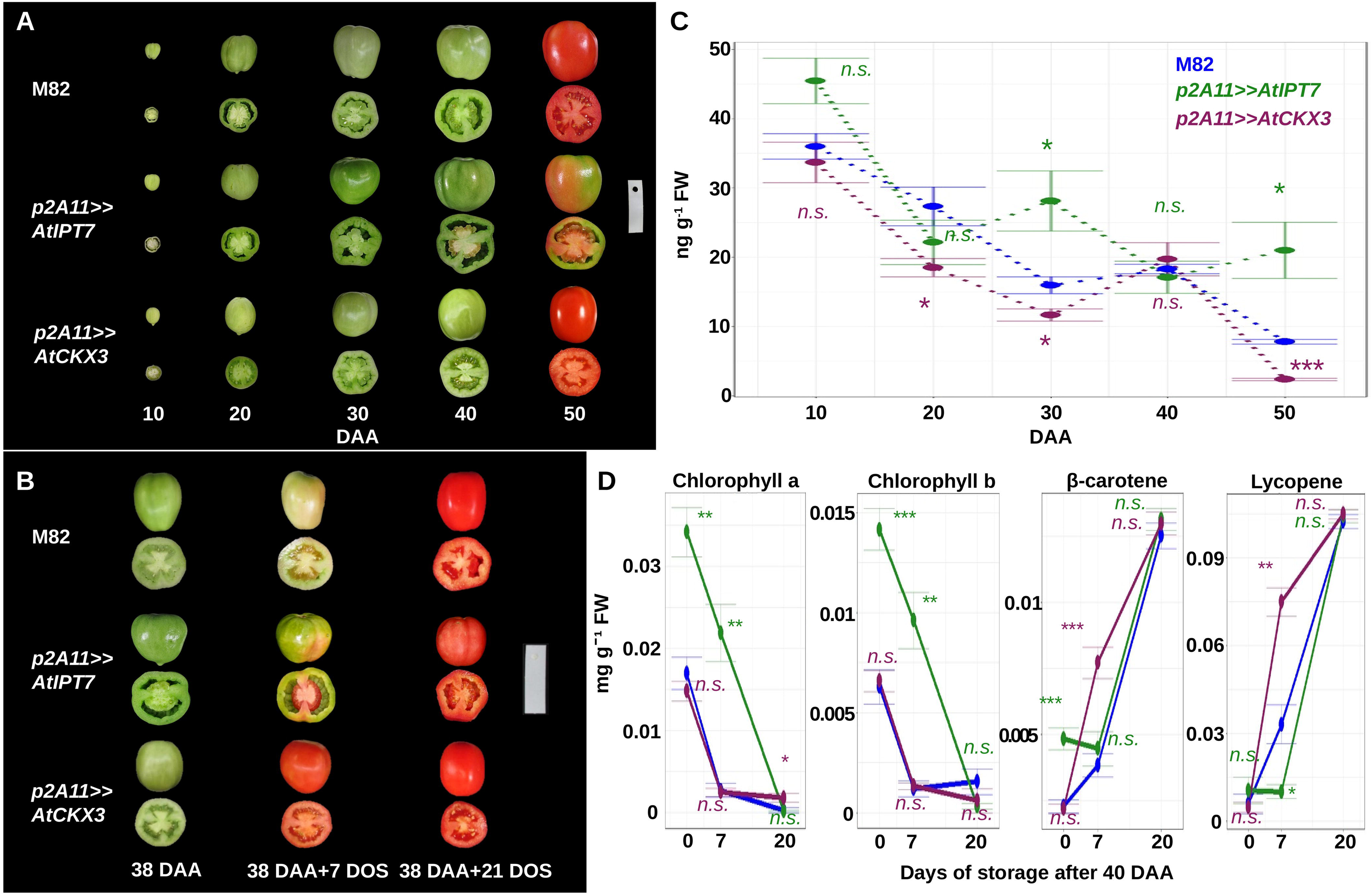
Cytokinin levels during the p2A11 developmental window modulate fruit maturation and ripening on the plant and during postharvest storage. (*A*) Representative whole fruits and equatorial sections of wild-type M82, *p2A11>>AtIPT7* and *p2A11>>AtCKX3* collected between 10 and 50 d after anthesis (DAA). (*B*) Representative fruits of the same genotypes harvested at 38 DAA and stored under shelf-life conditions for 7 and 21 d. (*C*) *trans*-Zeatin (tZ) concentration in the pericarp at 10–50 DAA. (*D*) Chlorophyll a, chlorophyll b, β-carotene and lycopene contents in the pericarp at 40, 47 and 60 DAA. In C,D, Blue, M82; dark green, *p2A11>>AtIPT7*; purple, *p2A11>>AtCKX3*. Values are means ± SE; in (*C*), n = 4-8 biological replicates (each a pool of 10 fruits); in (*D*), n = 5–8 fruits per genotype and time point. Asterisks indicate significant differences of the corresponding genotype (indicated by color) from M82 at the same time point (two-sided Welch’s t-test): *, P ≤ 0.05; **, P ≤ 0.01; ***, P ≤ 0.001; n.s., not significant, FW, fresh weight. In (A-B), bars = 6 cm.

These differences were even more pronounced under postharvest conditions, which more closely mimic commercial harvesting and ripening practices. Fruits harvested at 38-40 DAA and stored under shelf-life conditions showed notable differences in ripening progression. After ∼7 days, M82 fruits reached the turning stage, whereas *p2A11>>AtIPT7* fruits remained predominantly green, with only patchy pigmentation of the pericarp but strong red pigmentation in locular tissues. In contrast, the *p2A11>>AtCKX3* fruits were already fully ripe (Fig. 2B). By 21 days of storage, both M82 and *p2A11>>AtIPT7* fruits had reached the red ripe stage; however, *p2A11>>AtIPT7* fruits still displayed residual green sectors and speckles on the fruit surface, indicating persistent spatial heterogeneity in ripening (Figs. 1A and 2 A and B).

Consistent with these visual observations, spectrophotometric pigment analysis (30) confirmed marked differences in pigment dynamics among the genotypes. *p2A11>>AtIPT7* pericarps retained higher chlorophyll a/b levels and accumulated more β-carotene than other genotypes during storage, although all lines eventually declined to similarly low chlorophyll levels. Notably, chlorophyll degradation in *p2A11>>AtIPT7* fruits was delayed by about 14 days compared with M82 and *p2A11>>AtCKX3* (Fig. 2D). Conversely, lycopene and β-carotene accumulated most rapidly in *p2A11>>AtCKX3* fruits, consistent with their accelerated ripening phenotype, although all genotypes reached comparable overall levels by day 21 (Fig. 2D).

To directly link these phenotypes to endogenous CK levels, we performed liquid chromatography-mass spectrometry (LC-MS) analysis of pericarp tissues from M82, *p2A11>>AtIPT7*, and *p2A11>>AtCKX3* fruits at 10, 20, 30, 40, and 50 DAA. We quantified the bioactive CKs trans-zeatin (tZ) and isopentenyladenine (iP), as well as their riboside precursors (tZR, iPR), and DHZR, the riboside precursor of dihydrozeatin (DHZ). In M82, tZ was the predominant CK, with concentrations declining from ∼36 ng g⁻¹ at 10 DAA to ∼7.8 ng g⁻¹ at 50 DAA (Fig. 2C).

In *p2A11>>AtIPT7* pericarps, tZ levels were significantly higher than in M82 at 30 and 50 DAA, while tZR levels were elevated across all developmental stages. iPR levels were higher between 10 and 40 DAA and remained detectable at 50 DAA, whereas they were not detected in M82 pericarps. DHZR levels were also elevated at 30 and 50 DAA. Low but detectable levels of bioactive iP were detected throughout development (10 to 50 DAA) only in *p2A11>>AtIPT7* fruits (*SI Appendix*, Fig. S3A). In contrast, *p2A11>>AtCKX3* pericarps showed significantly reduced tZ levels at 20, 30, and 50 DAA and decreased tZR levels between 20 and 50 DAA. Although iPR levels were slightly elevated, absolute concentrations remained low overall, and iP was not detected (*SI Appendix*, Fig. S3A). Analysis of *pE8>>AtIPT7* fruits showed no significant differences in tZ levels relative to M82 between 30 and 50 DAA. However, at 50 DAA, all CK ribosides were strongly elevated, and both the bioactive iP and its precursor iPR were detected in these fruits, whereas neither compound was detected in the pericarps of 50-DAA M82 fruits. (*SI Appendix*, Fig. S3B).

Together, these data demonstrate that promoter-specific modulation of CK levels produces distinct temporal profiles of CK accumulation that align with altered CK response patterns and ripening phenotypes. Notably, CK perturbation during the 10-40 DAA window was associated with altered pericarp pigmentation dynamics and delayed ripening, whereas ripening-stage CK perturbation had only limited phenotypic effects.

Finally, to validate these findings independently of genetic manipulation, we treated attached wild-type fruits with the synthetic cytokinin forchlorfenuron (CPPU) during either an extended developmental window (10-35 DAA) or a late developmental window (33-38 DAA). In both treatments, fruits treated with the same CPPU concentration received the same overall amount of synthetic cytokinin. However, the application schedule differed: the 10-35 DAA treatment involved five weekly applications, whereas the 33-38 DAA treatment involved five daily applications immediately before ripening. Following treatment, fruits were harvested and monitored for ripening progression under postharvest shelf-life conditions. Application of 40 ppm CPPU during the 10-35 DAA window resulted in pronounced and persistent alterations in fruit pigmentation throughout ripening, which remained evident after 21 days of storage. In addition, prolonged CPPU treatment significantly delayed chlorophyll degradation and altered β-carotene accumulation, demonstrating long-lasting effects on pigment metabolism (*SI Appendix*, Fig. S4). In contrast, application of 40 ppm CPPU during the 33-38 DAA window had only minor effects on fruit color during early ripening and no detectable effects after four days of storage, except for a small difference in hue angle at 21 d (*SI Appendix*, Fig. S5). These results independently support the conclusion that tomato ripening is particularly sensitive to changes in CK activity during the 10-35 DAA developmental period.

### Cytokinin activity during the 10-40 DAA developmental window shapes fruit anatomy and firmness

In addition to changes in pigmentation, fleshy fruit ripening is associated with softening, alterations in sugar and acid content, and water loss (31, 32). Previous studies have shown that both exogenous CK application and genetic manipulation of CK levels affect fruit anatomy (17, 18, 20). Building on our finding that CK activity during the 10-40 DAA developmental window regulates pigmentation dynamics, we next investigated whether it also affects fruit anatomical and physiological traits, acidity and total sugar content in *p2A11>>AtIPT7* and *p2A11>>AtCKX3* fruits.

During early fruit development, no clear differences in fruit shape or pigmentation patterns were observed between the three tested genotypes (M82, *p2A11>>AtIPT7*, *p2A11>>AtCKX3*) up to 10 DAA. However, by 20 DAA, pigmentation differences in *p2A11>>AtIPT7* fruits were visually apparent (Fig. 2A). At the same stage, sectioned *p2A11>>AtIPT7* fruits showed increased air space between locular tissue and pericarp relative to M82, whereas *p2A11>>AtCKX3* fruits showed reduced air space. These differences became more pronounced by 30-40 DAA (Fig. 2A). To quantify these structural differences, intact 40 DAA (breaker stage) fruits from M82, *p2A11>>AtIPT7*, and *p2A11>>AtCKX3* were subjected to micro-computed tomography (micro-CT) analysis and the volume of internal spaces measured. The CT data confirmed the visual observations, revealing a greater proportion of large internal air spaces in *p2A11>>AtIPT7* fruits and a reduced proportion in *p2A11>>AtCKX3* fruits, relative to M82 (Fig. 3A). Furthermore, CT analysis of these fruits during postharvest storage confirmed that the differences in internal air-space architecture observed at BR were maintained throughout ripening (Figs. 2A and 3A and *SI Appendix*, Fig. S6).

**Fig. 3.**
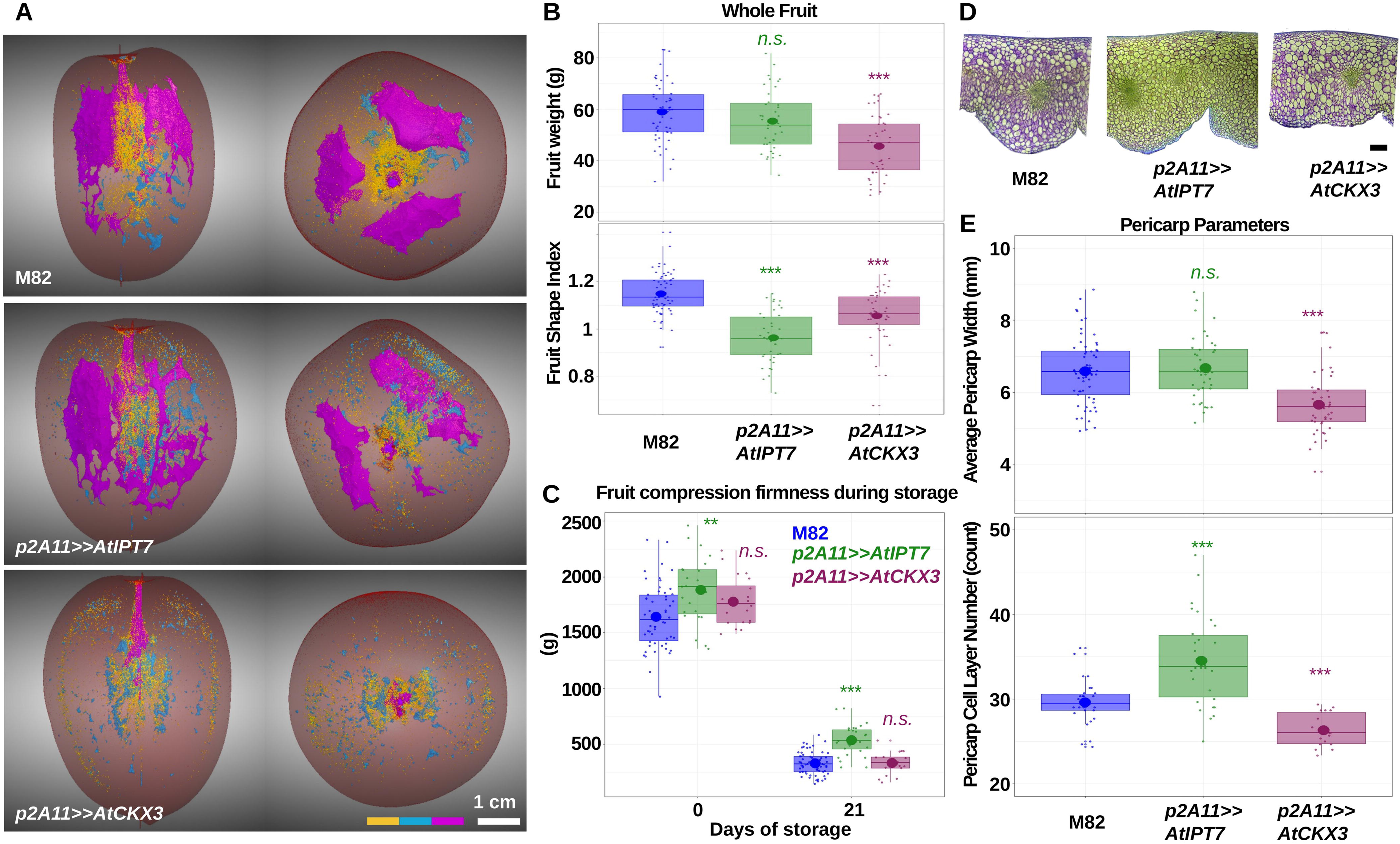
p2A11-mediated cytokinin modulation alters fruit morphology, internal structure and pericarp anatomy. (*A*) X-ray computed tomography (CT) scans of whole breaker-stage fruits of M82, *p2A11>>AtIPT7* and *p2A11>>AtCKX3*, in side and top views, showing the distribution of internal airspaces by volume class: light brown–red, fruit tissue; yellow, < 0.0064 mm³; blue, 0.0064–6.4 mm³; magenta, > 6.4 mm³; bar = 1 cm. (*B*) Fruit weight (top) and fruit shape index (bottom) at 40 d after anthesis (DAA). (*C*) Fruit compression firmness at harvest (40 DAA) and after 21 d of shelf-life storage. (*D*) Representative equatorial pericarp sections of 35 DAA fruits; bar = 1 mm. (*E*) Equatorial pericarp width (top) and number of pericarp cell layers (bottom) at 35 DAA. In (B, C, E), blue, M82; dark green, *p2A11>>AtIPT7*; purple, *p2A11>>AtCKX3*. Boxes show the median and interquartile range; whiskers extend to the 5th and 95th percentiles; small dots are individual fruits, and large dots are means. In (*B*), n = 39–61; (*C*), 20–64; (E, top), 40–61; and (E, bottom), 18–30 fruits per genotype and time point. Asterisks indicate significant differences from M82 at the same time point: Dunnett’s test (B, C, E top) or, where variances were unequal (Levene’s test, P ≤ 0.001), two-sided Welch’s t-test (E, bottom). **, P ≤ 0.01; ***, P ≤ 0.001; n.s., not significant.

Despite these internal structural differences, fruit weight of *p2A11>>AtIPT7* fruits was not significantly reduced compared to M82, whereas *p2A11>>AtCKX3* fruits were significantly smaller. Both *p2A11>>AtIPT7* and *p2A11>>AtCKX3* fruits showed a reduced shape index, indicating a more rounded morphology than M82 (Fig. 3B).

We next assessed fruit mechanical properties using a TA.XT plus compression assay (Fig. 3C). At harvest (40 DAA), *p2A11>>AtIPT7* fruits were significantly firmer than M82, while *p2A11>>AtCKX3* fruits did not differ significantly in firmness from M82. After 21 days of shelf-life storage, *p2A11>>AtIPT7* fruits remained firmer than M82, consistent with their delayed pigmentation dynamics. In contrast, despite their accelerated pigmentation progression, *p2A11>>AtCKX3* fruits retained firmness comparable to that of M82 after storage.

Fruit composition analysis showed that after 21 days of storage, *p2A11>>AtIPT7* and *p2A11>>AtCKX3* fruits had similar total soluble solids (TSS), with only minor differences in pH and acidity compared to M82. Similarly, no significant differences in water loss were detected among genotypes during storage (*SI Appendix*, Fig. S7).

The pronounced effects of CK manipulation on pericarp development prompted us to investigate whether epidermal morphology was also affected. Scanning electron microscopy (SEM) imaging of 35 DAA fruits revealed that fruit surfaces were largely smooth in M82, *p2A11>>AtCKX3*, and *pE8>>AtIPT7*, with only occasional epidermal protrusions, whereas *p2A11>>AtIPT7* fruits exhibited pronounced protrusions (*SI Appendix*, Fig. S8). In approximately 5-10% of *p2A11>>AtIPT7* fruits, these protrusions were visible to the naked eye and occasionally developed into prickle-like outgrowths (*SI Appendix*, Fig. S8C).

Since pericarp structure and developmental patterns largely determine fruit anatomy (33, 34), we next examined pericarp organization in detail. Toluidine blue-stained equatorial sections of 35 DAA fruits were used to measure pericarp thickness and quantify cell layer number (Fig. 3 D and E). Pericarp thickness was similar between M82 and *p2A11>>AtIPT7* fruits, whereas *p2A11>>AtCKX3* pericarps were significantly thinner (Fig. 3E, top). Notably, *p2A11>>AtIPT7* pericarps contained significantly more cell layers than M82, whereas *p2A11>>AtCKX3* pericarps had fewer layers (Fig. 3E, bottom). These observations suggest that, despite similar overall thickness, *p2A11>>AtIPT7* pericarps contain a greater number of smaller cells, whereas the reduced thickness of *p2A11>>AtCKX3* pericarps likely reflects fewer cell layers. Collectively, these findings indicate that CK levels regulate pericarp cell proliferation during the 10-40 DAA window, and suggest that elevated CK activity may prolong post-anthesis cell division beyond its normal arrest. In contrast, reduced CK levels may limit cell division, resulting in fewer pericarp cell layers.

Together, these results indicate that CK manipulation during the 10-40 DAA developmental window affects not only pigmentation dynamics but also multiple aspects of fruit anatomy, including airspace architecture, epidermal morphology, pericarp organization, and fruit firmness, without substantially altering sugar accumulation or water loss.

### Cytokinin activity shapes the spatial pattern of ethylene response during ripening

Tomato ripening is tightly regulated by ethylene (8). We found that CK activity during the 10-40 DAA window controls pigmentation dynamics during ripening. Reduced CK (*p2A11>>AtCKX3*) accelerated pigmentation, whereas elevated CK (*p2A11>>AtIPT7*) delayed it (Fig. 2 A and B). We therefore asked whether these phenotypes reflect altered ethylene production.

Daily ethylene emission was measured in fruits harvested at 35 DAA (mature green [MG] stage in M82) and stored under shelf-life conditions for 14 d. Despite the marked ripening phenotypes, ethylene production did not differ significantly between the transgenic lines and M82 (Fig. 4A). Fruits harvested at 40 DAA (BR in M82) also showed comparable ethylene levels during the first 7 days of storage. The only difference was an increase in ethylene production by *p2A11>>AtIPT7* fruits on days 10-11 of storage (*SI Appendix*, Fig. S9D). These findings suggested that CK may influence the response to ethylene rather than ethylene biosynthesis itself.

**Fig. 4.**
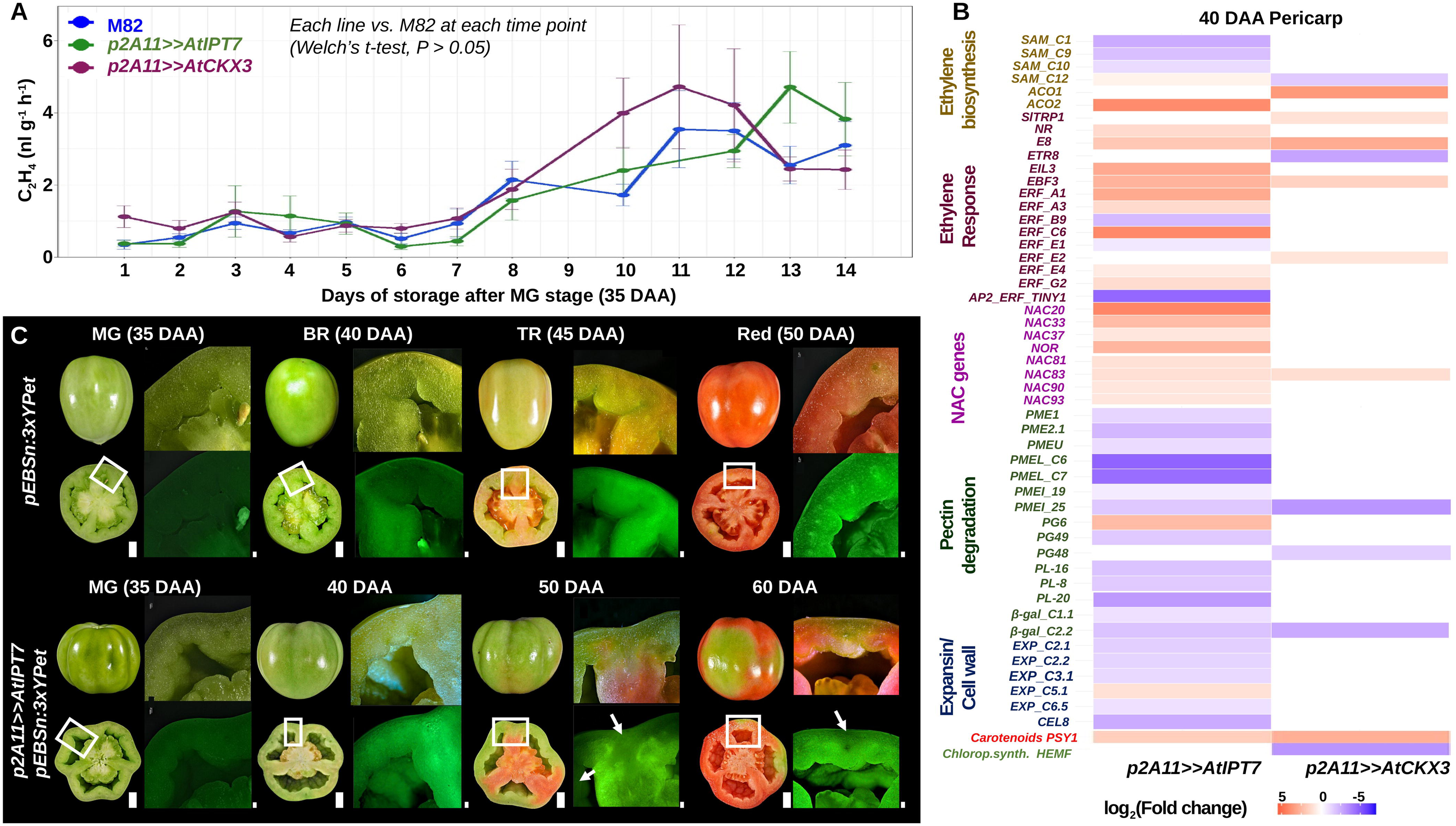
Cytokinin modulates ethylene responses without altering ethylene production. (*A*) Ethylene emission from M82, *p2A11>>AtIPT7* and *p2A11>>AtCKX3* fruits harvested at the mature-green stage (35 d after anthesis, DAA) and stored under shelf-life conditions for 14 d. Values are means ± SE of the same group of fruits measured repeatedly (n = 4-13 fruits per genotype and day; no measurements on day 9). Neither *p2A11>>AtIPT7* nor *p2A11>>AtCKX3* differed from M82 at any time point (two-sided Welch’s t-test on log-transformed values, P > 0.05). Blue, M82; dark green, *p2A11>>AtIPT7*; purple, *p2A11>>AtCKX3*. (*B*) Heat map of genes differentially expressed in 40 DAA pericarp of *p2A11>>AtIPT7* and *p2A11>>AtCKX3* relative to M82, grouped by function: ethylene biosynthesis and response, NAC transcription factors, cell wall modification and pigment metabolism. Only genes with adjusted P ≤ 0.05 and |log₂ fold change| ≥ 1 are shown; red, up-regulated; blue, down-regulated. (*C*) Whole fruits and equatorial sections of M82 (35-50 DAA) and *p2A11>>AtIPT7* (35-60 DAA), with stereomicroscope fluorescence images of the ethylene response reporter *pEBSn:3xYPet* (39). In M82 (upper row), the signal spreads from the septum into the pericarp and locular tissue between 45 and 50 DAA. In p2A11>>AtIPT7 (lower row), the signal is stronger than in M82 at 40 DAA but later becomes patchy: it is absent from the files of green cells (arrows) and strongest in cells changing color. White boxes in the sections mark the areas shown in the stereomicroscope images. Bars: 1 cm (camera images) and 1 mm (stereomicroscope images).

We next manipulated ethylene responses pharmacologically. Application of the ethylene perception inhibitor 1-methylcyclopropene (1-MCP) delayed pigmentation in M82 fruits but only mildly delayed pigmentation in *p2A11>>AtCKX3* fruits. In *p2A11>>AtIPT7* fruits, 1-MCP caused a notable additional delay relative to both untreated *p2A11>>AtIPT7* fruits and M82 controls (*SI Appendix*, Figs. S9 and S10). Conversely, ethephon, a synthetic ethylene-releasing compound, accelerated pigmentation in all genotypes, but genotype-specific ripening differences persisted. In *p2A11>>AtIPT7* fruits, green patches and uneven pericarp pigmentation remained even after 21 d of storage (*SI Appendix*, Fig. S11). Likewise, 1-MCP and ethephon delayed or accelerated softening, respectively, in most genotypes, but neither treatment changed the relative differences in firmness between genotypes (*SI Appendix*, Figs. S9–S11). Together, these findings indicate that CK activity during the 10-40 DAA developmental window influences the spatial and temporal progression of ethylene-driven ripening without substantially altering ethylene production.

To determine how CK manipulation affects the pericarp response to ethylene, we analyzed transcriptomes of 40 DAA pericarps from M82, *p2A11>>AtIPT7*, and *p2A11>>AtCKX3* fruits. Pericarps were sampled before any visible pigmentation change (*SI Appendix*, Fig. S12 and Datasets S1 and S2). We first examined the expression of genes associated with ethylene biosynthesis and signaling. Ethylene biosynthesis genes showed contrasting expression patterns in the two lines. Three of four S-adenosylmethionine synthetase (SAMS) genes were downregulated in *p2A11>>AtIPT7*. In *p2A11>>AtCKX3*, *ACO1*, which encodes ACC oxidase, an enzyme that catalyzes the conversion of ACC to ethylene (35, 36), was upregulated 12.7-fold (2^3.67^) (Fig. 4B).

The expression levels of ethylene response genes were nevertheless largely unchanged or even increased in *p2A11>>AtIPT7* pericarps. In *p2A11>>AtCKX3*, most ethylene response genes were expressed at levels similar to those in M82, although the ripening marker *E8* (28, 36) was upregulated 8.2-fold (2^3.04^=8.2). The expression of genes in downstream ripening pathways diverged further between the two lines. In *p2A11>>AtIPT7*, multiple cell wall-degrading genes were downregulated despite the apparent maintenance or activation of ethylene-responsive gene expression. In *p2A11>>AtCKX3*, most cell wall-modifying genes were expressed at M82 levels. Both lines showed significantly increased expression of the carotenoid biosynthesis gene *PSY1* (37), with the stronger increase observed in *p2A11>>AtCKX3* (7.5-fold vs. 3.4-fold in *p2A11>>AtIPT7*). Only *p2A11>>AtCKX3* showed significantly reduced expression (9.2-fold) of the chlorophyll biosynthesis gene *HEMF* (38) (Fig. 4B and Dataset S2).

These profiles suggest that reduced CK levels prime the pericarp for ripening, whereas elevated CK appears to uncouple the spatial pattern of ethylene responsiveness from the progression of downstream ripening programs. Given that pericarp samples from *p2A11>>AtIPT7* fruits average across regions displaying different ripening states, we next examined the spatial distribution of ethylene responses. To do so, we used the synthetic ethylene response reporter *pEBSn:3xYPet* (39), introgressed into the *p2A11>>AtIPT7* background, and compared it with *pEBSn:3xYPet* in M82. No reporter signal was detected in 35 DAA fruits of either genotype. At 40 DAA, reporter activity in M82 was largely confined to the septum, whereas in *p2A11>>AtIPT7*, reporter activity already extended into the pericarp (Fig. 4C).

Between 45 and 50 DAA, the M82 signal spread progressively from the septum through the pericarp and locular tissue. It reached uniform expression across all fruit domains at the red-ripe stage (Fig. 4C, upper panel). In contrast, in *p2A11>>AtIPT7* fruits the signal did not spread uniformly but became patchy. It was strong in domains undergoing pigmentation change and absent from files of pericarp and septum cells that remained green (Fig. 4C, lower panel, arrows).

These patterns suggest that elevated CK levels do not simply delay ethylene signaling but instead generate spatial heterogeneity in the ethylene response, resulting in a mosaic of tissue domains that differ in ethylene responsiveness.

Collectively, these findings show that CK activity during the 10-40 DAA window has little effect on ethylene production but reshapes the tissue response to ethylene. Reduced CK levels accelerate the ripening response, while elevated CK abundance produces a distinct, spatially uneven response, with an early enhanced phase followed by localized attenuation of ethylene responsiveness in subsets of pericarp and septum cells, rather than a uniform delay.

### Cytokinin and ABA levels are inversely related, and ABA partially restores pigmentation in CK-elevated fruits

Building on our findings that CK activity during the 10-40 DAA developmental window regulates the timing and spatial uniformity of fruit pigmentation during ripening, we next asked whether this effect is mediated through interactions with other hormonal pathways. Previous studies have shown that ABA-deficient mutants (*hp3*, *flc*, *sit*) display delayed and uneven pigmentation patterns, resembling those observed in *p2A11>>AtIPT7* fruits (40–42), whereas exogenous ABA application promotes ripening (43). This prompted us to examine whether CK-dependent modulation of ripening involves changes in ABA levels.

To address this, we used liquid chromatography mass spectrometry (LC-MS) to quantify ABA levels in pericarp tissues from the same samples used for CK profiling (Fig. 2C and *SI Appendix*, Fig. S3). This analysis revealed significantly higher ABA levels in *p2A11>>AtCKX3* fruits at 10 and 20 DAA, and significantly reduced ABA levels in *p2A11>>AtIPT7* fruits at 20, 40, and 50 DAA (Fig. 5A), compared with M82. Interestingly, ABA levels were also reduced in *p2A11>>AtCKX3* pericarps at 50 DAA, possibly reflecting compensatory regulation at late developmental stages that does not affect fruit ripening dynamics.

**Fig. 5.**
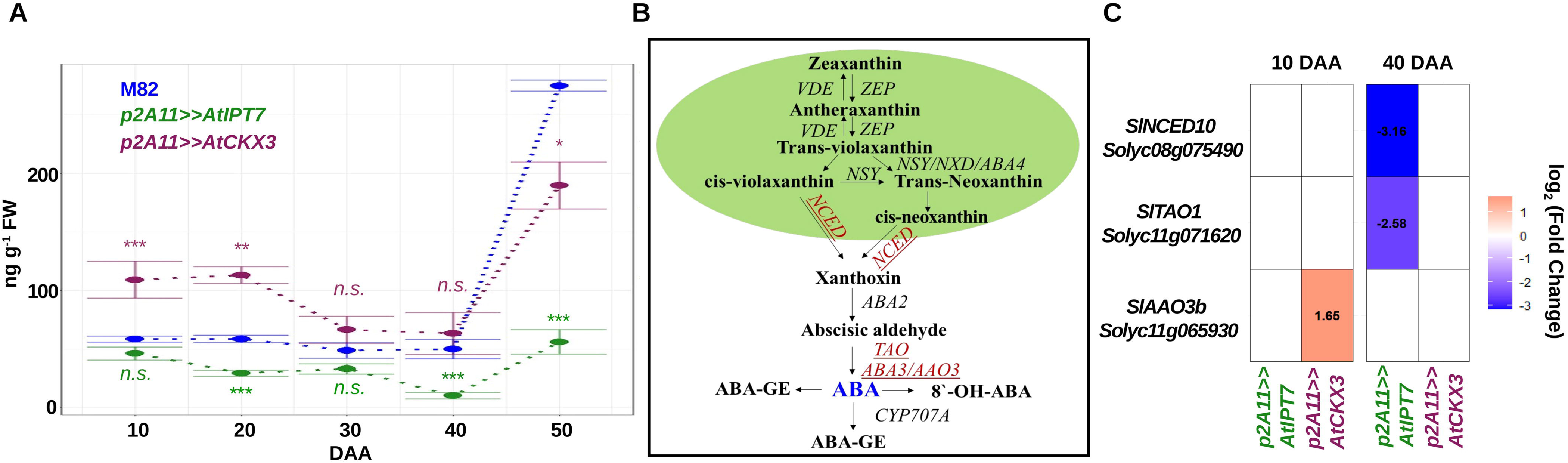
Cytokinin modulation is inversely related to abscisic acid (ABA) accumulation and alters ABA biosynthetic gene expression in the developing pericarp. (*A*) ABA concentration in the pericarp of M82, *p2A11>>AtIPT7* and *p2A11>>AtCKX3* at 10–50 d after anthesis (DAA). Blue, M82; dark green, *p2A11>>AtIPT7*; purple, *p2A11>>AtCKX3*. Values are means ± SE; n = 3–7 biological replicates (each a pool of 10 fruits); FW, fresh weight. Asterisks indicate significant differences from M82 at the same time point (two-sided Welch’s t-test): *, P ≤ 0.05; **, P ≤ 0.01; ***, P ≤ 0.001; n.s., not significant. (*B*) Schematic of the ABA biosynthetic pathway in tomato (based on ref. 64). Genes differentially expressed in the transgenic lines are shown in red; green shading marks plastid-localized steps. (*C*) Heat map of expression changes (log₂ fold change relative to M82) of ABA biosynthetic genes in *p2A11>>AtIPT7* and *p2A11>>AtCKX3* pericarp at 10 and 40 DAA. Only genes with adjusted P ≤ 0.05 (DESeq2, Benjamini–Hochberg) in at least one comparison are shown.

To determine whether these changes are associated with altered expression of ABA metabolic genes (Fig. 5B), we analyzed the transcriptomes of 10 DAA pericarps (initiation of *p2A11* activity (25)) and previously generated datasets from 40 DAA pericarps (*SI Appendix*, Fig. S12 and Datasets S1 and S2). In *p2A11>>AtCKX3* fruits at 10 DAA, the ABA biosynthetic gene *SlAAO3b* was upregulated 3.1-fold (2^1.65^) (Fig. 5C), consistent with increased ABA levels (Fig. 5A). In contrast, no significant transcriptional changes in ABA metabolic pathway genes were detected in *p2A11>>AtIPT7* fruits at 10 DAA. However, at 40 DAA, the expression of *SlNCED10* and *SlAAO1*, both of which are involved in ABA biosynthesis, was significantly reduced (8.9- and 6-fold, respectively) (Fig. 5C and Dataset S1), consistent with decreased ABA levels in these tissues (Fig. 5A).

To determine whether increasing ABA levels during the 10-40 DAA developmental window affects fruit ripening, we applied exogenous s-abscisic acid (s-ABA; ProTone SG 20) to developing fruits between 10 and 38 DAA. Five successive s-ABA treatments of individual fruits promoted ripening in a dose-dependent manner, including faster pigmentation transitions and enhanced softening (*SI Appendix*, Fig. S13 A and B). To test whether ABA counteracts the CK-dependent ripening phenotype, M82 and *p2A11>>AtIPT7* fruits were dipped in 800 ppm s-ABA at 10–38 DAA (Fig. 6). Unlike ethephon (*SI Appendix*, Fig. S11), s-ABA partially rescued both the delayed and patchy pigmentation of *p2A11>>AtIPT7* fruits (Fig. 6A). The non-red area of treated *p2A11>>AtIPT7* fruits was smaller than that of untreated fruits after 14 d (53% vs 90%) and 21 d of storage (12% vs 51%) and did not differ from that of untreated M82 fruits (Fig. 6B). Colorimeter measurements further confirmed this effect. After 14 d, treated *p2A11>>AtIPT7* fruits had higher a* values (18.2 vs 4.1) and lower hue angles (55° vs 82°) than untreated *p2A11>>AtIPT7* fruits. After 21 d, their a* values exceeded those of both untreated *p2A11>>AtIPT7* and M82 fruits (Fig. 6 C and D).

**Fig. 6.**
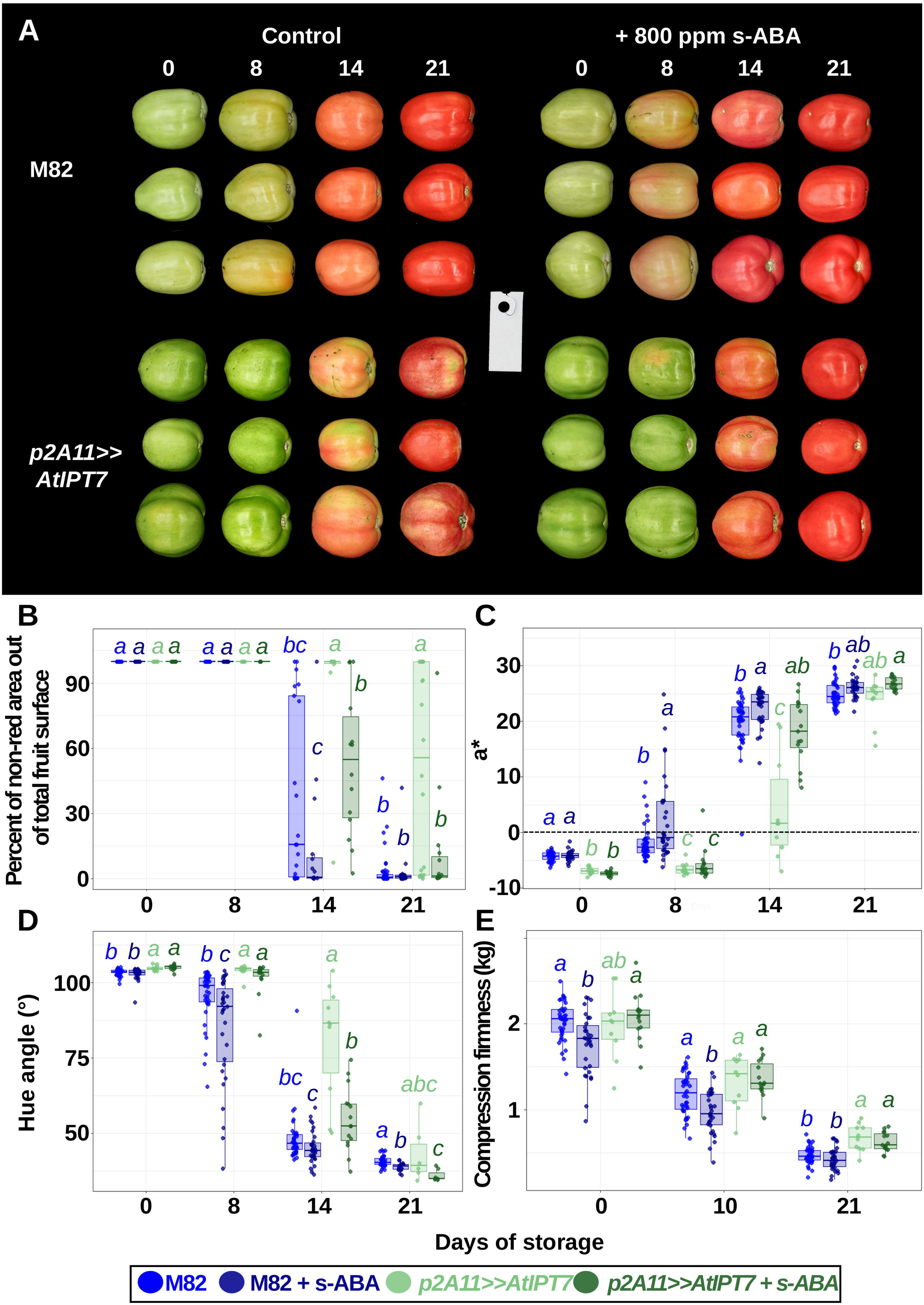
Exogenous (S)-abscisic acid (s-ABA) advances color change, but not softening, in cytokinin-elevated p2A11>>AtIPT7 fruit. (*A*) Representative M82 and *p2A11>>AtIPT7* fruits, untreated or treated with 800 ppm s-ABA at 10–38 d after anthesis (DAA), harvested at 40 DAA and photographed after 0, 8, 14, and 21 d of shelf-life storage; bar = 6 cm. (*B*) Non-red area (% of the visible fruit surface not classified as red) determined by image analysis, an index of incomplete and uneven coloring. (*C*) Colorimeter a* (green to red; dotted line, a* = 0). (*D*) Colorimeter hue angle (higher values, greener; lower values, redder). (*E*) Compression firmness (kilogram). In (B-E) Blue, untreated M82; dark blue, s-ABA-treated M82; light green, untreated *p2A11>>AtIPT7*; dark green, s-ABA-treated *p2A11>>AtIPT7*. Boxes show the median and interquartile range; whiskers extend to 1.5 × the interquartile range, and dots are individual fruits. Different letters indicate significant differences among groups within a time point (Games–Howell test, P ≤ 0.05). In (B-E) n = 10-44 fruits per group and time point, except *p2A11>>AtIPT7* on day 8 in (*B*) (n = 5 untreated, and n = 3 s-ABA-treated) and on day 21 in (*D*) (n = 6 untreated, and n= 7 s-ABA-treated).

s-ABA also advanced color change in M82, although to a lesser extent (a* after 8 d, 2.3 vs -1.8; non-red area after 14 d, 13% vs 38%). Treated M82 fruits were softer than untreated fruits at harvest and after 10 DOS, but not after 21 DOS. s-ABA did not affect the firmness of *p2A11>>AtIPT7* fruits (Fig. 6E) and did not alter fruit weight, shape index, or water loss (*SI Appendix*, Fig. S13 A–E). Moreover, after 21 DOS, chlorophyll a, chlorophyll b, and lycopene contents did not differ between treated and untreated fruits. β-Carotene in treated *p2A11>>AtIPT7* fruits was 18% higher than in untreated M82 but did not differ from untreated *p2A11>>AtIPT7* (*SI Appendix*, Fig. S13 F–I).

Together, these results suggest that the CK–ABA balance during the 10-40 DAA window affects the rate and uniformity of ethylene-driven pigmentation. s-ABA applied during that developmental window reduced the non-red area of *p2A11>>AtIPT7* fruits more effectively than postharvest ethephon (Fig. 6 and *SI Appendix*, Fig. S11), consistent with a model in which CK-ABA balance modulates pericarp competence to ripen.

## Discussion

### Developmental timing-dependent effects of cytokinin on ripening competence

Previous studies suggested that CK suppresses tomato fruit ripening (19, 21), although the developmental stage and mechanism underlying this effect remained unclear. Our results demonstrate that the impact of CK on ripening depends strongly on developmental timing. Here, we show that CK activity specifically during the 10-40 DAA developmental window profoundly affects both pericarp anatomy and downstream ripening progression, whereas modulating CK levels after ripening initiation has little effect on these processes. These findings identify an immature fruit developmental window during which CK influences the establishment of ripening competence, and indicate that the effects of CK on fruit maturation are highly stage-dependent.

Our observations align with reports that manipulating CK levels in immature fruits alters fruit anatomy and maturation dynamics (17, 18, 20, 21). Both our study and recent work by Gan et al. (20) and Chen et al. (21) used promoters active during immature fruit development (24, 25) and observed comparable effects of CK depletion on fruit anatomy and accelerated ripening. Delayed ripening following ectopic CK elevation during immature fruit development was first demonstrated by Martineau et al. (19). More broadly, our results identify developmental timing as a major determinant of CK function during fruit maturation. Elevated CK levels during the *2A11-*dependent developmental window profoundly altered pericarp organization, fruit anatomy, and ripening progression. In contrast, altering CK levels after breaker-stage initiation using the *E8* promoter had minimal effects on ripening or fruit anatomy (Figs. 1 and 3 and *SI Appendix*, Figs. S1 and S8). These observations reconcile previous studies by showing that the effects of CK on fruit development and ripening depend not only on hormone abundance but also on the specific developmental stage at which CK action is exerted.

The stage-specific effects of CK manipulation are also consistent with earlier reports that exogenous CK application during very early floral and post-fertilization stages promotes parthenocarpic fruit development and affects fruit growth (17, 18), but does not strongly alter ripening (18). Collectively, these observations suggest that CK performs distinct functions at successive stages of pericarp development, initially promoting fruit set and tissue proliferation, and later modulating the acquisition of developmental competence required for coordinated ripening. Consistent with this model, elevated CK levels prolonged pericarp cell proliferation and altered tissue organization, whereas CK depletion reduced pericarp thickness and cell layer number. These developmental differences were accompanied by pronounced effects on fruit firmness and pigmentation dynamics during ripening, supporting the idea that developmental events occurring during immature fruit growth directly influence later ripening competence.

### A cytokinin-abscisic acid balance may influence pericarp developmental competence

The stage-specific effects of CK on fruit maturation suggest that CK does not directly regulate ripening but instead influences pericarp developmental state before ripening begins. Chen et al. (21) proposed that accelerated ripening in CK-deficient fruits is associated with premature activation of ethylene biosynthetic pathways. Although our transcriptional analyses similarly detected changes in expression of several ethylene biosynthetic genes, we did not observe substantial differences in ethylene emission between CK-deficient, CK-elevated, and control fruits at key ripening stages. Moreover, inhibition of ethylene perception by 1-MCP delayed ripening in both control and CK-deficient fruits while largely preserving the relative differences between genotypes (*SI Appendix*, Figs. S9 and S10). Similarly, exogenous ethephon accelerated pigmentation in all genotypes but did not eliminate genotype-specific differences in ripening dynamics (*SI Appendix*, Fig. S11). Comparable trends were also observed by Chen et al. (21). Together, these observations suggest that the differences in ripening progression between CK-deficient and CK-elevated fruits cannot be explained solely by alterations in ethylene production. Instead, they suggest that CK regulates developmental competence for ripening, thereby influencing how fruit tissues respond to ethylene rather than how much ethylene they produce.

Importantly, the uneven pericarp pigmentation associated with elevated CK levels, first described by Martineau et al. (19), resembles the heterogeneous ripening phenotypes previously reported in ABA-deficient tomato mutants (40–42). Consistent with these observations, our analyses revealed an inverse relationship between CK and ABA levels in developing pericarp tissues (Figs. 2 and 5 and *SI Appendix*, Fig. S3). CK-deficient fruits exhibited elevated ABA levels and increased expression of the ABA biosynthetic gene *SlAAO3b*, whereas fruits with elevated CK levels showed reduced ABA accumulation and downregulation of key ABA biosynthetic genes (Fig. 5). Furthermore, exogenous ABA reduced the non-red area of CK-elevated fruits to M82 levels and partially rescued their delayed color change (Fig. 6). Notably, ABA treatment reduced the non-red patches of CK-elevated fruits more effectively than ethephon, suggesting that the heterogeneous ripening phenotype of CK-elevated fruits cannot be explained solely by altered ethylene responsiveness.

Together, these findings support a model in which CK influences the acquisition of pericarp developmental competence through modulation of ABA accumulation during immature fruit development (Fig. 7). We propose that the ABA-CK balance during the 10-40 DAA developmental window determines the competence of the pericarp to translate ethylene signals into coordinated ripening responses. As fruit maturation progresses, CK levels gradually decline while ABA levels increase, progressively enabling pericarp tissues to initiate pigmentation transitions and other ripening-associated processes in response to ethylene. Under high ABA/CK ratios, relatively low ethylene levels may suffice to promote ripening, whereas at low ABA/CK ratios, even elevated ethylene levels may fail to trigger coordinated ripening responses. Together, our findings suggest that the ABA-CK balance acts as a developmental gating mechanism determining tissue competence for ethylene response and climacteric ripening.

**Fig. 7.**
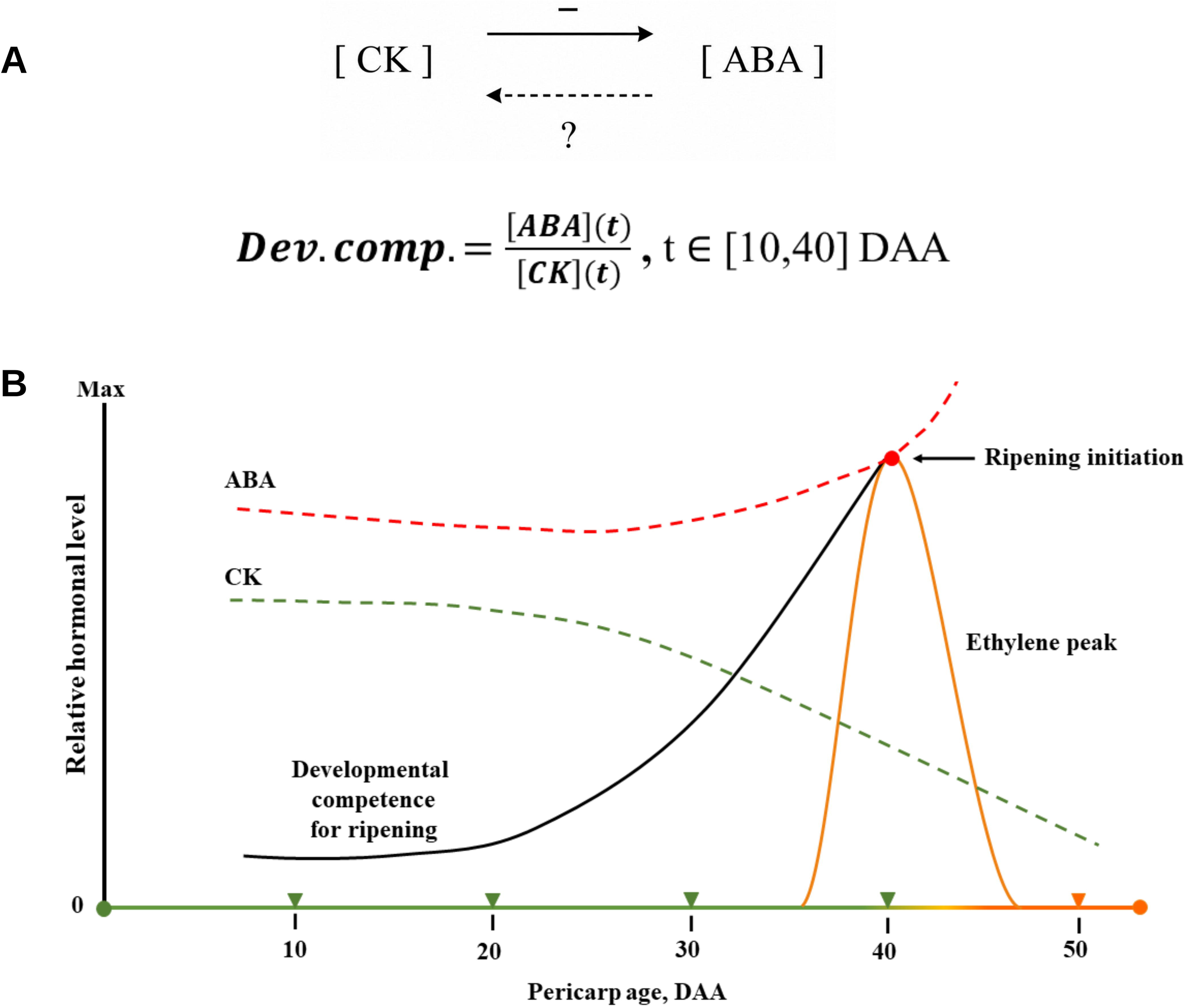
Proposed model of cytokinin–abscisic acid (CK-ABA) regulation of pericarp developmental competence and ripening initiation in tomato. (*A*) CK and ABA show antagonistic dynamics during fruit development, with CK negatively affecting ABA accumulation in the pericarp; a reciprocal effect of ABA on CK levels is possible but was not tested in this study. We propose that pericarp competence to ripen is set by the ratio of ABA to CK during the developmental window of 10–40 days after anthesis (DAA), expressed as a competence index C(t) = ABA/CK, for 10 ≤ t ≤ 40 DAA. As C(t) rises and reaches a critical threshold, the pericarp becomes competent to translate ethylene signals into ripening initiation; below this threshold, tissues respond only partially to ethylene. (*B*) Schematic time course of CK and ABA levels, the gradual acquisition of developmental competence, and the subsequent ethylene peak that triggers ripening once competence is reached. The x-axis shows DAA; colors indicate the change in pericarp pigmentation during ripening.

### A CK-ABA antagonism may act as a conserved regulator of tissue maturation states

The inverse relationship between CK and ABA levels in developing tomato pericarps may reflect a broader regulatory mechanism controlling tissue maturation and longevity in plants. Interactions between CK and ABA have previously been implicated in leaf senescence, where elevated CK levels are associated with delayed senescence and maintenance of chlorophyll accumulation (44). Consistent with this concept, downregulating the rice cytokinin degradation gene *OsCKX11* increases CK levels, suppresses ABA biosynthetic genes, including *OsNCED1*, reduces ABA accumulation, and delays chlorophyll degradation and senescence (45).

Evidence for antagonistic interactions between CK and ABA has also been reported in non-climacteric fruits, where the two hormones exert opposing effects on tissue maturation in strawberry receptacles (46). Together with our findings, these observations suggest that CK-ABA-mediated regulation of tissue maturation may represent a conserved developmental module operating across multiple plant organs and fruit types. Within this framework, climacteric ripening may represent a specialized maturation program superimposed on a more fundamental CK-ABA-dependent mechanism that controls developmental competence and tissue aging.

## Materials and Methods

### Plant material and growth conditions

All lines were in the tomato (*Solanum lycopersicum* L.) cv M82 background. Cytokinin (CK) levels were manipulated with the LhG4/OP transactivation system (22). The operator lines *OP:AtIPT7* and *OP:AtCKX3* (23) were crossed to the *p2A11:LhG4*, active during immature fruit development (25, 26), and *pE8:LhG4*, active at ripening onset (25) drivers, and the resulting F₁ plants are referred to as *p2A11>>AtIPT7*, *p2A11>>AtCKX3* and *pE8>>AtIPT7*. CK and ethylene responses were visualized with the *TCSn:mNeonGreen-NLS* (29) and *pEBSn:3xYPet* (39) reporters (crosses in *SI Appendix*, *SI Materials and Methods*). Plants were grown in temperature-controlled glasshouses at the ARO Volcani Institute, Israel (25: 15°C, day: night), except those used for micro-computed tomography (micro-CT; *SI Appendix*, *SI Materials and Methods*). Flowers were tagged at anthesis, and fruit age is given as days after anthesis (DAA). Unless stated otherwise, harvested fruits were stored at 22°C and 75% relative humidity (RH), and storage time is given as days of storage (DOS).

### Fruit treatments

Treatment solutions contained 0.025% (v/v) Triton X-100, and control fruits were dipped in the same solution without the active compound. Forchlorfenuron (CPPU; Guliver E.C., Chemia S.p.A., Italy; 5–40 ppm) was applied to attached fruits by 2-s dips at 10, 17, 24, 31 and 35 DAA (10–35 DAA series) or at 33, 34, 35, 36 and 38 DAA (33–38 DAA series), so that each fruit received the same total amount of CPPU in both series. (*S*)-Abscisic acid (s-ABA; ProTone SG 20, Valent BioSciences, Libertyville, IL, USA; 100– 800 ppm) was applied by 2-s dips at 10, 17, 24, 31 and 38 DAA; for Fig. 6, fruits treated with 800 ppm s-ABA or mock solution were harvested at 40 DAA. Breaker fruits (40 DAA) were exposed for 24 h at 22°C to 584 ppb 1-methylcyclopropene (1-MCP; SmartFresh™, AgroFresh, Philadelphia, PA, USA) in sealed 0.2 m³ chambers, with control fruits in identical chambers without 1-MCP. Mature green fruits (35 DAA) were dipped for 5 s in 960 ppm ethephon (Ethrel®; Bayer, Leverkusen, Germany) at harvest and after 3 and 6 d of storage. Sample sizes and further details are given in *SI Appendix*, *SI Materials and Methods*.

### Fruit measurements

Peel color was measured with a CR-400 Chroma Meter (Konica Minolta, Tokyo, Japan) as the mean of three equatorial readings per fruit and expressed in CIELAB space (L*, a*, b*, chroma C* and hue angle h°). Compression firmness was measured with a TA.XTplus Texture Analyzer (Stable Micro Systems, Godalming, UK) fitted with a 5-mm cylindrical probe and is expressed in g. Ethylene production of individual fruits was measured by gas chromatography and expressed as nl g⁻¹ FW h⁻¹. Chlorophyll *a*, chlorophyll *b*, β-carotene and lycopene were determined spectrophotometrically (30) and expressed as mg g⁻¹ FW. Methods for titratable acidity, total soluble solids, water loss, fruit weight and shape index, pericarp histology and micro-CT are given in *SI Appendix*, *SI Materials and Methods*.

### Hormone quantification

CKs and ABA were extracted from pericarp collected 4 h after dawn and quantified by LC–MS/MS on an Acquity UPLC–Xevo TQ MS system (Waters, Milford, MA, USA) against isotope-labeled internal standards (*SI Appendix*, *SI Materials and Methods* and Table S1). Concentrations are expressed as ng g⁻¹ FW.

### Transcriptome analysis

Equatorial pericarp was collected at 10 and 40 DAA (three biological replicates per genotype), and libraries were prepared with MARS-seq 2.0 (47). Reads were mapped to the tomato genome SL4.00 (ITAG4.0) with STAR (48) and counted with ESAT (49) (*SI Appendix*, *SI Materials and Methods*). Differential expression of each genotype relative to M82 was tested with DESeq2 (50), and differentially expressed genes (DEGs) were defined as |log₂ fold change| ≥ 1 with Benjamini–Hochberg adjusted *P* ≤ 0.05 (51) (Datasets S1 and S2). Raw reads have been deposited in the NCBI Sequence Read Archive under BioProject PRJNA1563093.

### Imaging and image analysis

Fruits were photographed with digital cameras, reporter fluorescence was imaged with an SMZ25 stereomicroscope (Nikon, Tokyo, Japan), and fruit surfaces were examined by scanning electron microscopy (*SI Appendix*, *SI Materials and Methods*). For Fig. 6, fruit color was quantified from photographs with a custom Python script written with the assistance of a large language model (Claude Opus 5.5; Anthropic) and validated by the authors (*SI Appendix*, *SI Materials and Methods*). Pixels with hue angle < 44° were classified as red, and the non-red area was calculated as the percentage of the fruit surface not classified as red. Additional images of untreated *p2A11>>AtIPT7* fruits from independent harvests at the same developmental stage, stored in the same chamber for 14 and 21 d, were included.

## Statistical analysis

Individual fruits were the biological replicates, except for titratable acidity and total soluble solids (juice pooled from five fruits), LC–MS/MS (3-4 replicates of 10-fruit pools), and MARS-seq (three replicates per genotype). Each transgenic line or treatment was compared with its own control (M82 or untreated fruits) at the same developmental stage or storage time. Data are shown as means ± SE or as box plots (median, interquartile range and whiskers to 1.5× the interquartile range). Differences were considered significant at *P* ≤ 0.05 (*, *P* ≤ 0.05; **, *P* ≤ 0.01; ***, *P* ≤ 0.001).

Homogeneity of variance was assessed with Levene’s test centered on the median (52, 53). When two or more lines or doses were compared with a single control, Dunnett’s test was used (54). For time courses (*SI Appendix*, Figs. S4 and S9–S11), Dunnett’s test was applied at every time point for consistency, including where Levene’s test indicated unequal variances. For single-time-point traits with unequal variances, each line was compared with M82 by a two-sided Welch’s *t*-test (55, 56). Hormone and pigment concentrations, ethylene production of mature green fruits (Fig. 4A) and experiments with a single treated group were analyzed with two-sided Welch’s *t*-tests against the control. Ethylene production in the 1-MCP experiment was log-transformed before Dunnett’s test. In the 2 × 2 design of Fig. 6 (genotype × s-ABA), the four groups were compared within each storage day with the Games–Howell test (57), and pre-planned contrasts were tested with Welch’s *t*-tests. Analyses were performed in R v.4.6.1 (58) with the packages car (59), multcomp (60), rstatix (61) and multcompView (62), and figures were drawn with ggplot2 (63).

## Data, Materials, and Software Availability

The data that support the findings of this study are available in the manuscript and *SI Appendix* (Table S1; Datasets S1 and S2). Raw MARS-seq reads are publicly available in the NCBI Sequence Read Archive (SRA) under BioProject accession PRJNA1563093 (BioSamples SAMN65351710-SAMN65351715).

## Supporting information

Data set1

Data set 2

## Acknowledgments

This research was supported by Research Grant Award No. IS-5524-22 from BARD, The United States - Israel Binational Agricultural Research and Development Fund.

Imaging data were acquired through the Cornell Institute of Biotechnology’s Cornell Biotechnology Resource Center Imaging Facility, with NIH S10OD025049 for the Bruker SkyScan 1276 micro-CT.

We thank Miss Hani Zemach for assistance with SEM imaging, Mr. Yosef Nahum and Mr. Haim Franko for assistance with greenhouse management and fruit production, Prof. Idan Efroni for critical review of the manuscript and for providing the *TCSn:mNeonGreen-NLS* marker, Professor Anna Stepanova and Professor José M. Alonso for providing the *pEBSn:3xYPet* marker, Professor Naomi Ori for providing *OP:AtIPT7* and *OP:AtCKX3* lines, and Dr. Alexander Feigel for consultation on the CK-ABA ripening competence model.

## Notes

https://www.ncbi.nlm.nih.gov/sra?term=PRJNA1563093

### Competing Interest Statement

The authors have declared no competing interest.

