## Supplemental figures and M and M for "An early cytokinin-abscisic acid balance shapes the pericarp response to ethylene during tomato ripening"

Corresponding author: Alexander Goldshmidt. Email: alexg@volcani.agri.gov.il


**This file includes:**

Supporting text (SI Materials and Methods)
Figures S1 to S13
Table S1
Legends for Datasets S1 and S2
SI References

**Other supporting materials for this manuscript include the following:**

Datasets S1 and S2

### SI Materials and Methods

#### Plant material and reporter lines

The operator lines *OP:AtIPT7* and *OP:AtCKX3* (1) were provided by N. Ori (The Hebrew University of Jerusalem), the *TCSn:mNeonGreen-NLS* reporter (2) by I. Efroni (The Hebrew University of Jerusalem) and the *pEBSn:3xYPet* reporter (3) by J. M. Alonso and A. N. Stepanova (North Carolina State University). To assess CK response, the homozygous *OP:AtIPT7*/*TCSn:mNeonGreen-NLS* line was crossed with the *p2A11:LhG4* and *pE8:LhG4* drivers. To assess ethylene response, the homozygous *pEBSn:3xYPet* line was crossed with the homozygous *p2A11:LhG4*/*OP:AtIPT7* ($F_4$) line.

#### Fruit treatments

**CPPU.** Forchlorfenuron (CPPU; Guliver E.C., Chemia S.p.A., Italy) was applied at 5, 10, 20 and 40 ppm in distilled water with 0.025% (v/v) Triton X-100. In the 10–35 DAA series, attached fruits were dipped for 2 s at 10, 17, 24, 31 and 35 DAA. In the 33–38 DAA series, fruits received the same solutions at 33, 34, 35, 36 and 38 DAA, so that fruits at a given concentration received the same total amount of CPPU in both series. Fruits were harvested at 38 DAA (Fig. S4) or 40 DAA (Fig. S5), and at least 18 fruits were analyzed per treatment.

**s-ABA.** (*S*)-Abscisic acid (s-ABA; ProTone SG 20, Valent BioSciences LLC, Libertyville, IL, USA) was applied at 100, 200, 400 and 800 ppm. Attached fruits were dipped for 2 s at 10, 17, 24, 31 and 38 DAA, and at least 16 fruits were analyzed per treatment. For Fig. 6, M82 and *p2A11>>AtIPT7* fruits treated with 800 ppm s-ABA or mock solution were harvested at 40 DAA on four harvest dates and stored for 21 d. Mock-treated M82 fruits from all concentration series were pooled as the untreated control (Fig. S13).

**1-MCP.** Breaker fruits (40 DAA) were held for 24 h at 22°C and 75% RH and then exposed for 24 h at 22°C to 584 ppb 1-methylcyclopropene (1-MCP; SmartFresh™, AgroFresh Inc., Philadelphia, PA, USA) in sealed 0.2 $m^3$ chambers. Control fruits were held in identical chambers without 1-MCP. Day 0 is the start of exposure, and treated fruits were returned to storage on day 1. Each genotype comprised 5-7 control and 11-17 treated fruits (Figs. S9 and S10).

**Ethephon.** Mature green fruits (35 DAA) were dipped for 5 s in 960 ppm ethephon, diluted from Ethrel® (480 g $l^{-1}$ ethephon; Bayer, Leverkusen, Germany) with 0.025% (v/v) Triton X-100, at harvest and again after 3 and 6 d of storage. Control fruits were dipped in Triton X-100 solution. Each genotype comprised 8-11 control and 9-12 treated fruits (Fig. S11).

#### Fruit measurements

**Ripening time.** Flowers on each plant were tagged once a week, and from 35 DAA the ripening stage of each tagged fruit was scored visually every day on the plant (Fig. S1). Stages followed the USDA color classification for fresh tomatoes (4): breaker (BR), the first clear change from green to tannish-yellow, pink or red on no more than 10% of the surface; and red ripe (RR), red on more than 90% of the surface.

**Color.** Peel color was measured with a CR-400 Chroma Meter (Konica Minolta, Tokyo, Japan) at three positions around the fruit equator, and the mean of the three readings was used for each fruit. Values are given in CIELAB space as lightness ($L^*$), $a^*$, $b^*$, chroma ($C^*$) and hue angle ($h°$). Where a hue or chroma value was missing, it was calculated from $a^*$ and $b^*$ as $h° = \mathrm{atan2}(b^*, a^*)$ and $C^* = (a^{*2} + b^{*2})^{0.5}$.

**Firmness.** Compression firmness was measured with a TA.XTplus Texture Analyzer (Stable Micro Systems, Godalming, UK) fitted with a 5-mm cylindrical probe. The maximum force was recorded at two equatorial positions per fruit and averaged, and is expressed in g (gram-force).

**Fruit weight and shape index.** Fruits were weighed at 40 DAA, and the shape index, was calculated as fruit length divided by maximum equatorial diameter; measured either via Fiji/Image J (5) software or by caliper.

**Ethylene production.** Individual fruits were sealed in 230-ml airtight containers for 1 h at 22°C. A 3-ml headspace sample was analyzed on a gas chromatograph (Varian 3300; Varian, Palo Alto, CA, USA) fitted with a flame ionization detector and a HayeSep T column, calibrated with a 1 ppm ethylene standard. Ethylene production is expressed as nl $g^{-1}$ FW $h^{-1}$ (FW, fresh weight).

**Pigments.** Chlorophyll *a*, chlorophyll *b*, β-carotene and lycopene were determined as described by Nagata & Yamashita (6). Pericarp tissue (1 g) was extracted in 10 ml acetone : hexane (4 : 6, v/v), and absorbance of the hexane phase was read at 663, 645, 505 and 453 nm. Contents are expressed as mg $g^{-1}$ FW. Extracts with an A645/A663 ratio outside the range of all other samples (one control and one CPPU-treated fruit, Fig. S5) were excluded as technical failures before analysis.

**Titratable acidity and total soluble solids.** Juice was pooled from five fruits per biological replicate, and five replicates were analyzed per genotype. Titratable acidity (TA) was determined by titration with 0.1 M NaOH to pH 8.2 and expressed as citric acid equivalents. Total soluble solids (TSS) were measured with a digital refractometer and expressed as °Brix.

**Water loss.** Fruits were weighed at harvest and after 21 d of storage. Water loss was expressed as the percentage of fresh weight lost per unit fruit surface area, with surface area estimated as an ellipsoid from two equatorial diameters and fruit height.

**Pericarp histology.** Fresh equatorial sections of 35 DAA fruits were cut by hand with a razor blade, dipped in 1% (w/v) toluidine blue for 3 s and imaged immediately with an SMZ25 stereomicroscope with an SHR Plan Apo 1× WD60 objective (Nikon). Pericarp width and the number of cell layers from the outer to the inner epidermis were measured at the same three positions on each section using caliper, and the mean of the three positions was used as one biological replicate (Fig. 3 D and E).

#### Hormone quantification by LC–MS/MS

Pericarp samples were collected 4 h after dawn, frozen in liquid nitrogen and stored at −80°C. Frozen tissue (*c.* 200 mg) was ground in liquid nitrogen and extracted for 60 min at 4°C with continuous mixing in 1 ml isopropanol : methanol : glacial acetic acid (79 : 20 : 1, v/v/v) containing isotope-labeled internal standards. After centrifugation (18 600 *g*, 15 min; iCEN-24R, Allsheng, Hangzhou, China), the pellet was re-extracted with 0.5 ml of the same solvent. The combined supernatants were dried under vacuum, dissolved in 200 µl 50% methanol, centrifuged and filtered through a 0.22-µm PVDF filter.

Samples (5 µl) were analyzed on an Acquity UPLC system coupled to a Xevo TQ MS triple-quadrupole mass spectrometer (Waters, Milford, MA, USA). Separation was performed on an Acquity UPLC BEH C18 column (1.7 µm, 2.1 × 100 mm) with a VanGuard BEH C18 precolumn (1.7 µm, 2.1 × 5 mm) at 35°C and 0.3 ml $min^{-1}$. The mobile phase was water (A) and acetonitrile (B), both with 0.1% (v/v) formic acid, run as an 18-min gradient (Table S1). Ionization was by positive-mode electrospray, with capillary 3.1 kV, cone 30 V, desolvation temperature 400°C, desolvation gas 565 l $h^{-1}$ and source temperature 140°C.

Abscisic acid (ABA), *trans*-zeatin (tZ), *trans*-zeatin riboside (tZR), dihydrozeatin riboside (DHZR), isopentenyladenine (iP) and isopentenyladenosine (iPR) were quantified by multiple reaction monitoring against their deuterated internal standards (transitions and retention times in

Table S1). Peaks were integrated in MassLynx v.4.1 (Waters), and concentrations are given as ng $g^{-1}$ FW. Analytes below the detection limit are shown as not detected (n.d.). Samples from two independent extraction and measurement runs were pooled for analysis.

#### Transcriptome analysis (MARS-seq)

Equatorial pericarp was collected at 10 and 40 DAA from M82, *p2A11>>AtIPT7* and *p2A11>>AtCKX3* fruits, with three biological replicates per genotype. Libraries were prepared with the MARS-seq 2.0 protocol (7) and sequenced as described therein. Poly-A/T stretches and Illumina adapters were trimmed with cutadapt (8), and reads shorter than 30 bp were discarded. Reads were mapped to the tomato genome SL4.00 (ITAG4.0 annotation; Sol Genomics Network) with STAR (9). Reads mapped to the same gene with the same unique molecular identifier (UMI) were counted once. Counts per gene were obtained with ESAT (https://github.com/garber-lab/ESAT; 10), using ITAG4.0 gene models extended by 1000 bases of 3′ UTR, and were corrected for UMI saturation. Area-proportional Venn diagrams of DEG overlaps (Fig. S12) were drawn with a custom Python script using Matplotlib (11), written with the assistance of a large language model (Claude Opus 5.5; Anthropic); gene counts in each overlap were checked by the authors against Venny 2.1 (12).

#### Imaging

**Fruit photography.** Whole fruits were photographed with a PowerShot SX520 HS (Canon, Tokyo, Japan) or a COOLPIX P950 (Nikon, Tokyo, Japan) digital camera. For internal views, fruits were cut equatorially immediately before imaging.

**Fluorescence stereomicroscopy.** Reporter fluorescence was imaged with an SMZ25 stereomicroscope with an SHR Plan Apo 1× WD60 objective (Nikon). mNeonGreen and YPet fluorescence were detected with a GFP filter set (excitation 470/40 nm, emission 525/50 nm). Exposure settings were identical within each experiment, and images were processed in NIS-Elements (Nikon).

**Scanning electron microscopy (SEM).** Pericarp samples were fixed overnight in FAA (3.7% formaldehyde, 5% acetic acid and 50% ethanol), dehydrated through a graded ethanol series (50, 60, 70, 80 and 90%) followed by five changes of 100% ethanol, and critical-point dried (CPD K850; Quorum Technologies, Laughton, UK). Samples were sputter-coated with gold–palladium (SC7620; Quorum Technologies) and imaged with a MIRA 4 scanning electron microscope (TESCAN, Brno, Czech Republic).

**Micro-computed tomography (micro-CT).** Plants were grown in glasshouses in Ithaca, NY, USA, with 14 h of supplemental LED light (Elixia LX602c; Heliospectra, Göteborg, Sweden). Fruits were harvested at the stated DAA and scanned at the Cornell Institute of Biotechnology Imaging Facility on a SkyScan 1276 micro-CT (Bruker, Kontich, Belgium). The X-ray source (L10321; Hamamatsu, Hamamatsu City, Japan) was run at 100 kV and 200 µA with an Al + Cu filter and 200-ms exposure, at 40 µm per pixel and 16-bit depth. Images were reconstructed in NRecon v.1.7.4.2 with the InstaRecon engine v.2.0.4.5 and analyzed in Dragonfly 3D (Comet Technologies, Montréal, QC, Canada). Airspaces were segmented and assigned to the volume classes $< 0.0064$, 0.0064–6.4 and $> 6.4$ $mm^3$ (Fig. 3A and Fig. S6), with a custom R script.

**Image analysis of fruit color (Fig. 6).** Each fruit was photographed from the same side at harvest and after 8, 14 and 21 d of storage, on a black background with the same white paper label in every frame. Additional images of untreated *p2A11>>AtIPT7* fruits from independent harvests at the same developmental stage, stored in the same chamber for 14 and 21 d, were included. Images were analyzed with a custom Python script based on scikit-image (13), NumPy (14) and SciPy (15), written with the assistance of a large language model (Claude Opus 5.5; Anthropic) and checked by the authors. The white label served as a neutral reference for correcting exposure and white balance between photographs. Fruits were segmented from the background in CIELAB space, and the hue angle ($h = \text{atan2}(b^*, a^*)$) of each pixel was calculated. Pixels with $h < 44°$, the 95th percentile of pixel hue in untreated M82 fruits after 21 d of storage,were classified as red, and the non-red area of each fruit was calculated as the percentage of its surface not classified as red. To validate the analysis, the green area ($h \geq 111°$, the 5th percentile of pixel hue in untreated M82 fruits at harvest), the mean hue angle and the within-fruit SD of hue angle were also calculated. Image-derived mean hue agreed closely with colorimeter hue of the same fruits (Pearson $r = 0.98$ at 8 d, $n = 24$; $r = 0.95$ at 14 d, $n = 42$). The non-red area was the most informative measure of color change and is the only one presented (Fig. 6B).

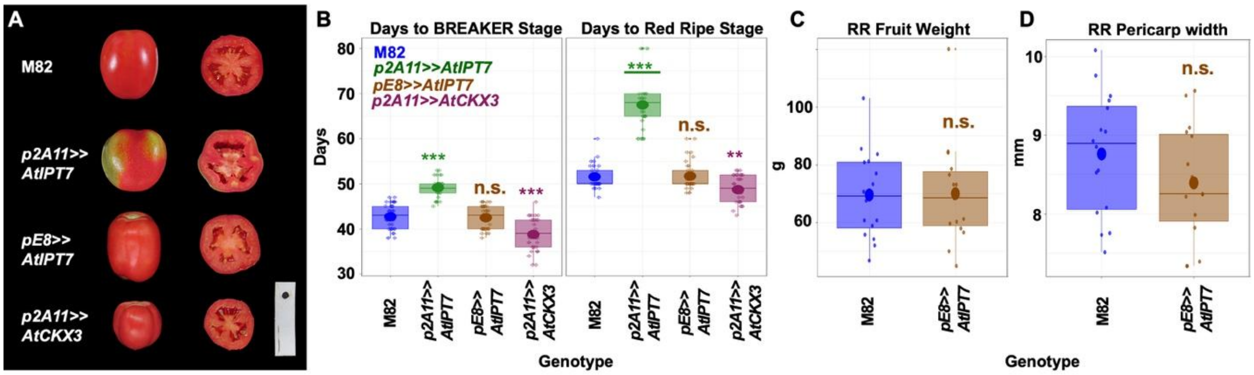


**Fig. S1. Ripening time and red-ripe fruit traits of cytokinin-modified tomato lines ripened on the plant.** (*A*) Whole and equatorially sectioned fruits at maximal on-plant color (red ripe, RR) of M82, *pE8>>AtIPT7* (50 d after anthesis, DAA), *p2A11>>AtIPT7* (65 DAA), and *p2A11>>AtCKX3* (45 DAA). *p2A11>>AtIPT7* fruits did not develop uniform pericarp pigmentation on the plant. (*B*) Time from anthesis to breaker (BR; first yellow spots on the pericarp; left) and to RR (maximal color; right) (n = 35 fruits per genotype). (*p2A11>>AtIPT7* fruits never reached uniform pericarp pigmentation, even by 100 DAA, when they began to decay on the plant; for this line, RR refers to the day maximal color was reached). (C, D) Fresh weight (*C*) and pericarp width (*D*) of RR fruits of M82 and *pE8>>AtIPT7* only (n = 15–16 fruits). Blue, M82; dark green, *p2A11>>AtIPT7*; purple, *p2A11>>AtCKX3*; brown, *pE8>>AtIPT7*. Boxes show the interquartile range (IQR) and median; whiskers extend to 1.5 × IQR; small dots are individual fruits; large dots are means. Asterisks in corresponding genotype colors indicate significant differences from M82 (Dunnett’s test: **, $P \leq 0.01$; ***, $P \leq 0.001$); n.s., not significant ($P > 0.05$). For *p2A11>>AtIPT7*, asterisks above days to RR are italicized and underlined to indicate the lack of uniform pericarp pigmentation in these fruits.

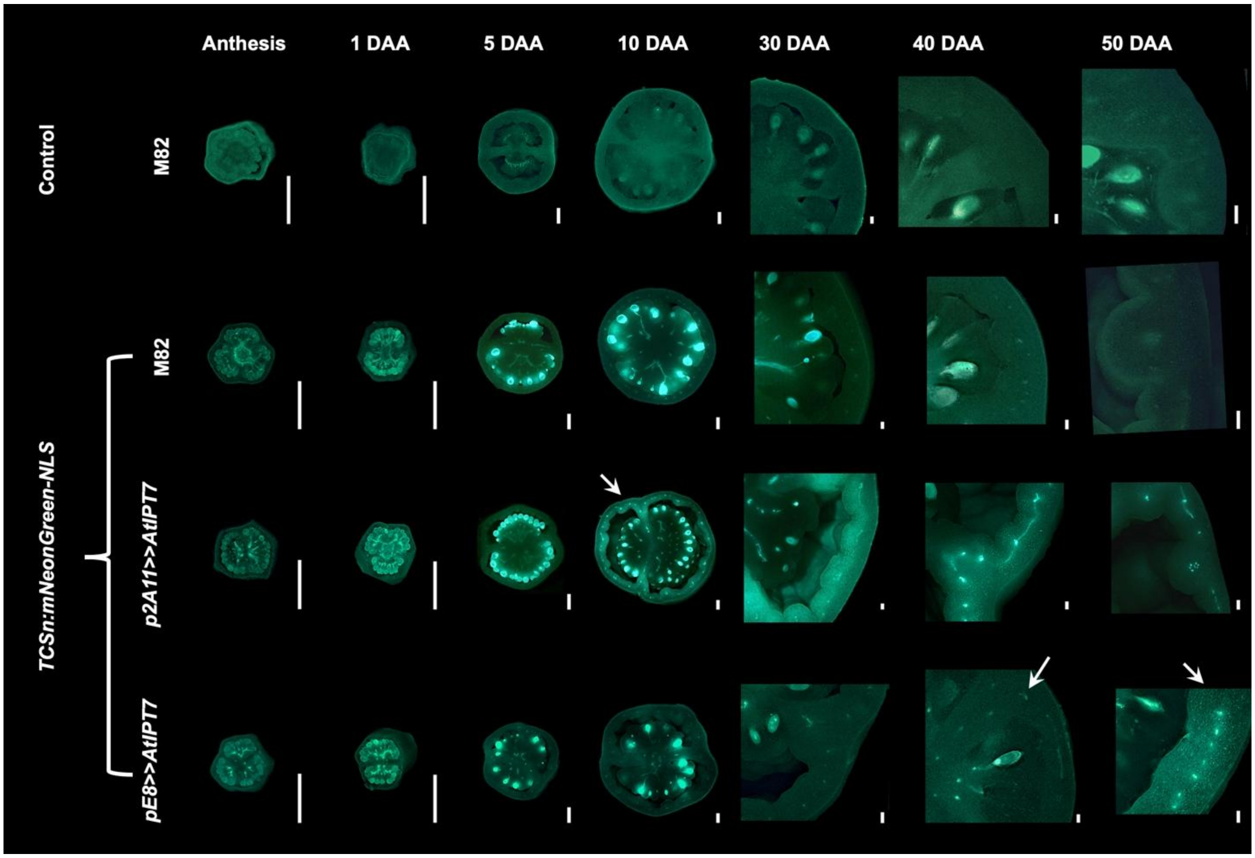


**Fig. S2. Activity of the cytokinin response reporter *TCSn:mNeonGreen-NLS* during fruit development in M82 and cytokinin-elevated fruits.** Fluorescence stereomicroscope images of developing fruits at the stages shown above each column (days after anthesis, DAA). Rows, from top to bottom: M82 without the reporter (autofluorescence control); M82 expressing *TCSn:mNeonGreen-NLS* (2); *p2A11>>AtIPT7* expressing the reporter; *pE8>>AtIPT7* expressing the reporter. All images were taken with the same settings. Arrows indicate differences in reporter activity relative to M82 at 10 DAA in *p2A11>>AtIPT7*, and at 40 and 50 DAA in *pE8>>AtIPT7*. Images are representative of at least 10 fruits per genotype and stage. Scale bars = 1 mm.

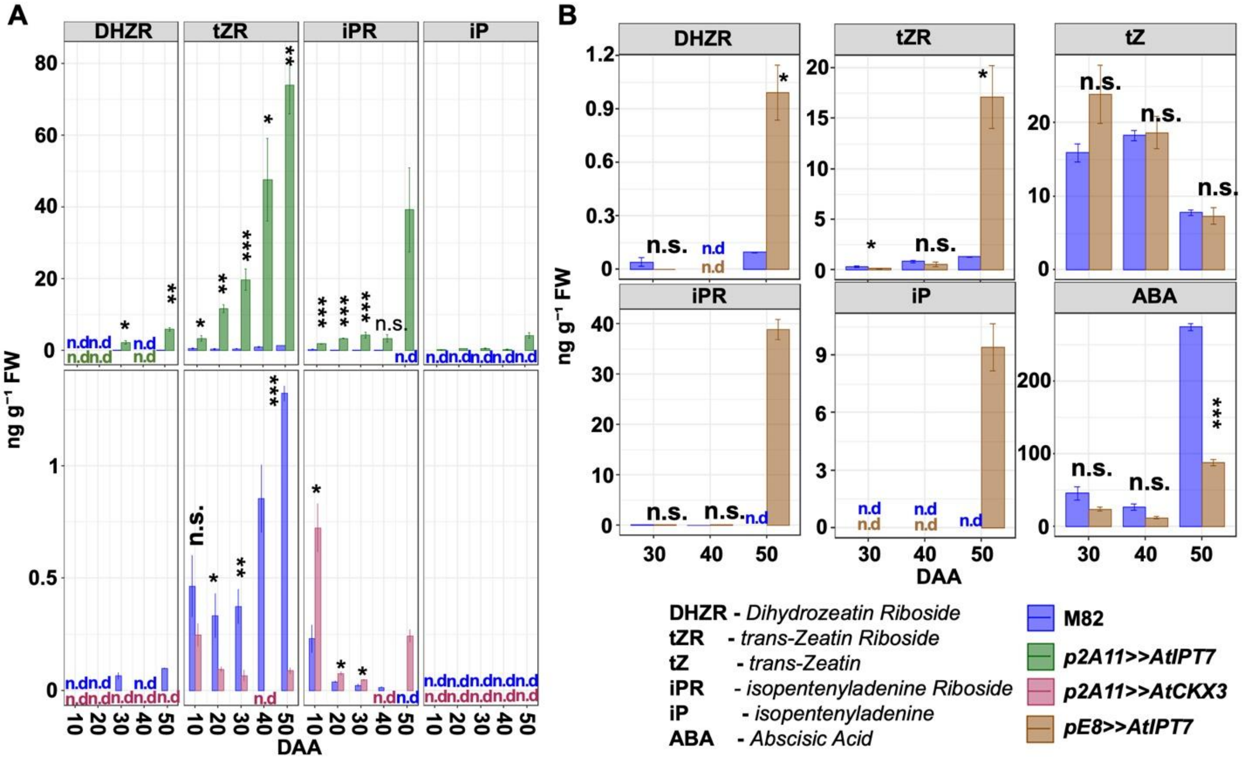


**Fig. S3. Cytokinin and ABA levels in developing pericarps of cytokinin-modified and M82 tomato fruits.** (*A*) Dihydrozeatin riboside (DHZR), trans-zeatin riboside (tZR), isopentenyladenine riboside (iPR), and isopentenyladenine (iP) in pericarps of M82 (blue) and *p2A11>>AtIPT7* (green; top) or *p2A11>>AtCKX3* (purple; bottom) at 10, 20, 30, 40, and 50 d after anthesis (DAA). (*B*) DHZR, tZR, iPR, trans-zeatin (tZ), iP, and ABA in pericarps of M82 (blue) and *pE8>>AtIPT7* (brown) at 30, 40, and 50 DAA. M82 values in (*B*) are from the same samples as in (*A*). Bars show means ± SE; concentrations are in ng $g^{-1}$ fresh weight (FW). Each biological replicate consisted of a pooled sample of 10 pericarps from 10 fruits collected from at least three plants; $n \geq 3$ biological replicates per genotype and stage, except M82 (DHZ-R) at 30 DAA, *p2A11>>AtIPT7* (iP) at 40 DAA, *p2A11>>AtCKX3* (TZ-R) at 30 DAA and *pE8>>AtIPT7* (iP-R) at 40 DAA ($n = 2$). Asterisks show differences from M82 at the same stage (Welch’s t-test: *, $P \leq 0.05$; **, $P \leq 0.01$; ***, $P \leq 0.001$; n.s., not significant $P > 0.05$). n.d., not detected (shown in the color of the genotype). No statistical test was performed where a metabolite was not detected in one genotype.

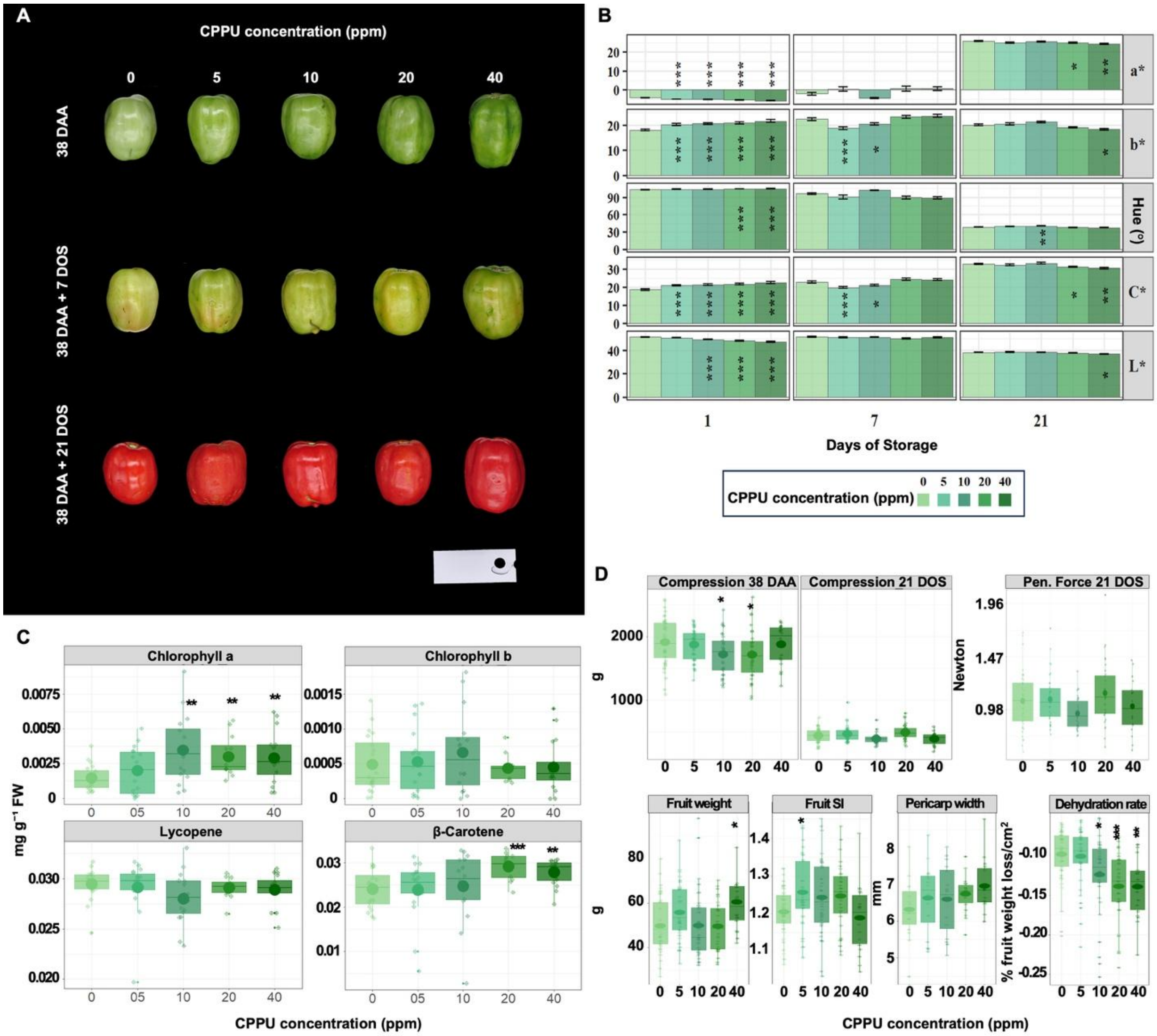


**Fig. S4. Effects of cytokinin (CPPU) treatment from 10 to 35 d after anthesis (DAA) on fruit color, pigments, morphology and postharvest traits.** Fruits were treated on the plant with the synthetic cytokinin N-(2-chloro-4-pyridyl)-N′-phenylurea (CPPU; 0, 5, 10, 20 or 40 ppm) between 10 and 35 DAA, harvested at 38 DAA, and stored at room temperature. (*A*) Representative fruits at harvest and after 7 and 21 d of storage (DOS). Scale bar = 6 cm. (*B*) Colorimeter values: a*, b*, hue angle (H, °), chroma (C*), and lightness (L*) at 1, 7, and 21 DOS. Bars show means ± SE; shades of green indicate CPPU concentration (n = 35–44 fruits for 0 ppm and 18–37 for each CPPU dose). (*C*) Chlorophyll a, chlorophyll b, β-carotene and lycopene contents ($mg\ g^{-1}$ FW), measured spectrophotometrically at 21 DOS (n = 12–20 fruits). (*D*) Compression firmness at harvest and at 21 DOS (*G*); penetration force at 21 DOS (N); fruit weight, shape index, and pericarp width at harvest; and water loss at 21 DOS (% fresh weight loss per $cm^2$ of fruit surface area, estimated from fruit dimensions) (n = 18–44 fruits; pericarp width, n = 15–18). In (C, D), boxes show the interquartile range (IQR) and median; whiskers extend to 1.5 × IQR; small dots are individual fruits, and large dots are means. Asterisks indicate significant differences from the 0 ppm control at the same time point (B and D: Dunnett’s test; C: Welch’s t-test; *, $P \leq 0.05$; **, $P \leq 0.01$; ***, $P \leq 0.001$); comparisons without asterisks are not significant.

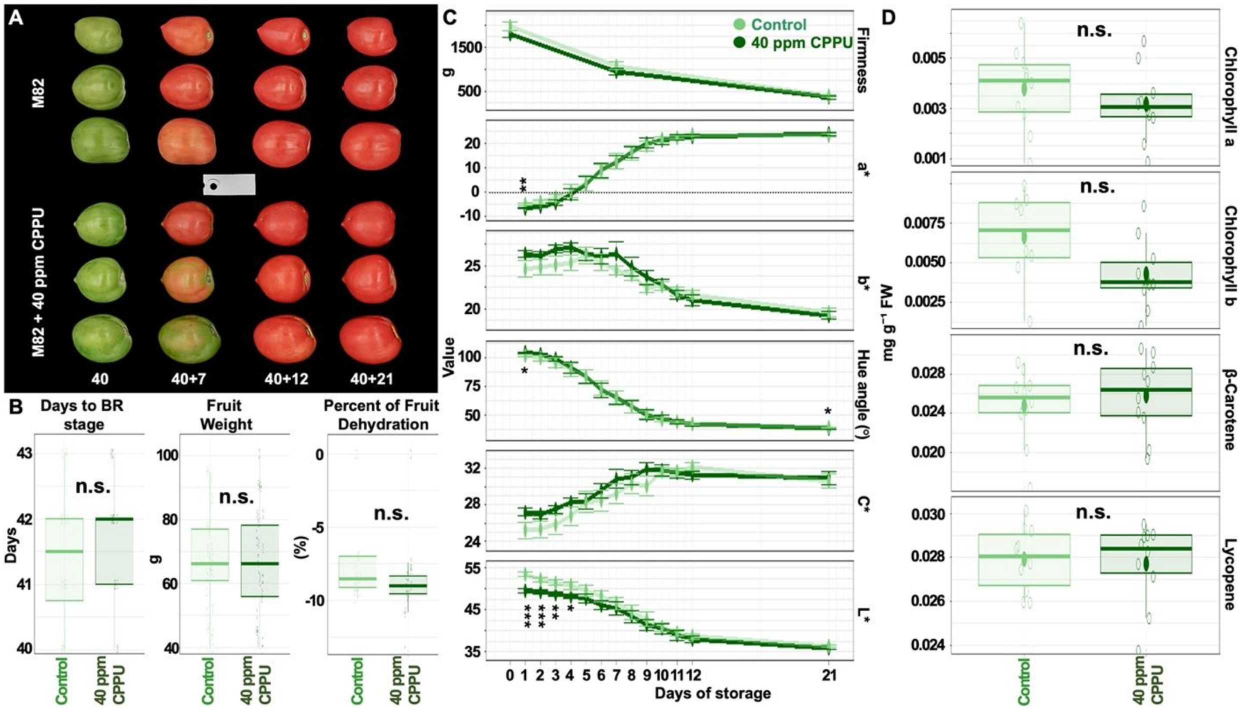



**Fig. S5. Limited effects of cytokinin treatment during the 33–38 d after anthesis (DAA) window on ripening progression.** (*A*) Untreated M82 fruits and fruits treated daily with 40 ppm of the synthetic cytokinin N-(2-chloro-4-pyridyl)-N′-phenylurea (CPPU) between 33 and 38 DAA. Fruits were harvested at 40 DAA and imaged at harvest and after 7, 12 and 21 d of storage at room temperature. Scale bar = 6 cm. (*B*) Time from anthesis to breaker (BR), fruit weight at harvest, and water loss after 21 d of storage (% of harvest weight). (*C*) Time course of compression firmness (top) and colorimeter values (a*, b*, Hue angle (h, °), chroma (C*), and lightness (L*)) during 21 d of storage; points are means ± SE. (*D*) Chlorophyll a, chlorophyll b, β-carotene and lycopene contents ($mg\ g^{-1}$ fresh weight (FW)) after 21 d of storage, measured spectrophotometrically. Pale green, untreated; dark green, CPPU-treated. In (B, D), boxes show the interquartile range (IQR) and median; whiskers extend to 1.5 × IQR; small dots are individual fruits, and large dots are means. Number of fruits (untreated / CPPU): time to BR, fruit weight, firmness and colorimeter values, $n = 12 / 13$; water loss, $n = 10 / 12$; pigments, $n = 9 / 9$. Differences between treatments were tested by Welch’s t-test (in C, at each time point separately): *, $P \leq 0.05$; **, $P \leq 0.01$; ***, $P \leq 0.001$; n.s., not significant ($P > 0.05$). In (*C*), time points without asterisks are not significantly different between treatments.

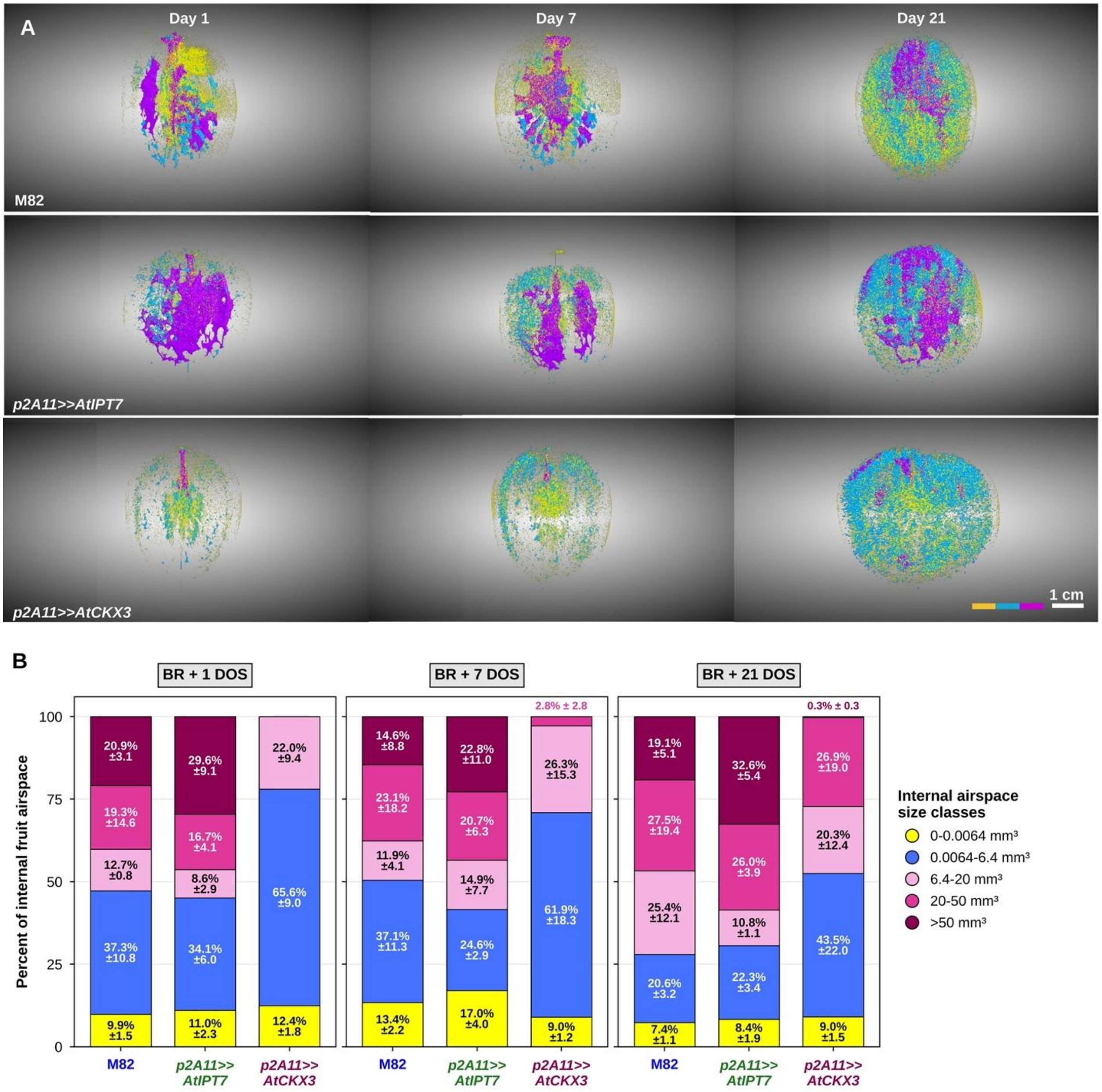



**Fig. S6. Internal airspace of M82, *p2A11>>AtIPT7* and *p2A11>>AtCKX3* fruits during storage, assessed by X-ray computed tomography (CT).** Fruits were harvested at the breaker (BR) stage and stored at room temperature. (*A*) Representative CT scans at 1, 7, and 21 days of storage (DOS): M82 (top), p2A11>>AtIPT7 (middle), and *p2A11>>AtCKX3* (bottom). Airspaces are colored by volume: yellow, < 0.0064 $mm^3$; royal blue, 0.0064–6.4 $mm^3$; magenta, > 6.4 $mm^3$. Scale bar = 1 cm. (*B*) Relative volume of each airspace size class, expressed as a percentage of total internal airspace volume, after 1, 7 and 21 DOS: yellow, < 0.0064 $mm^3$; royal blue, 0.0064–6.4 $mm^3$; pink, 6.4–20 $mm^3$; magenta, 20–50 $mm^3$; dark purple, > 50 $mm^3$.

Numbers within segments are means ± SE ($n$ = 2 fruits for M82 and n = 3 fruits for each transgenic line at each time point). Data are descriptive; no statistical tests were applied because of the small sample size.

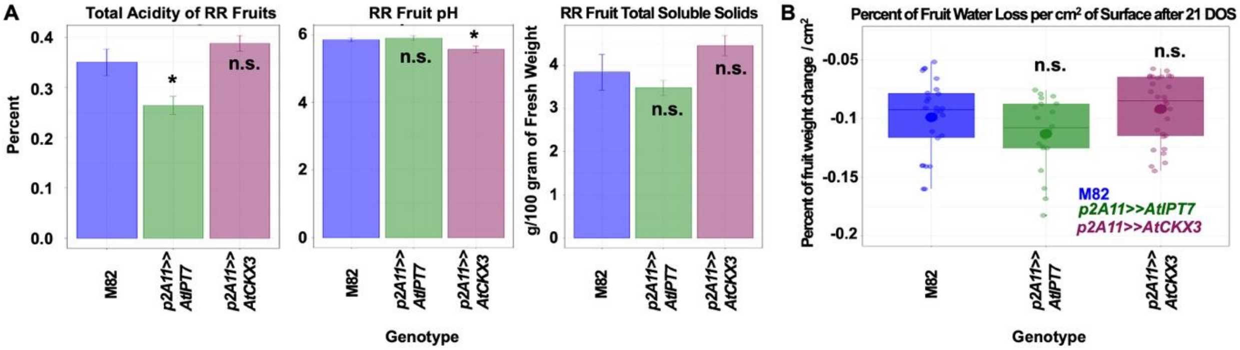


**Fig. S7. Fruit composition at the red ripe stage and water loss during storage in M82, *p2A11>>AtIPT7* and *p2A11>>AtCKX3* fruits.** (*A*) Titratable acidity (TA; % citric acid equivalents), pH and total soluble solids (TSS, °Brix) of red ripe fruits (RR; as defined in Fig. S1A). Bars show means ± SE (n = 5 biological replicates per genotype, each juice pooled from five fruits). (*B*) Water loss after 21 d of storage at room temperature (% fresh weight loss per $cm^2$ of fruit surface area, estimated from fruit dimensions) ($n \geq 18$ fruits per genotype). Boxes show the interquartile range (IQR) and median; whiskers extend to 1.5 × IQR; small dots are individual fruits, and large dots are means. Blue, M82; dark green, *p2A11>>AtIPT7*; purple, *p2A11>>AtCKX3*. Asterisks show differences from M82 (Dunnett’s test: *, $P \leq 0.05$); n.s., not significant ($P > 0.05$).

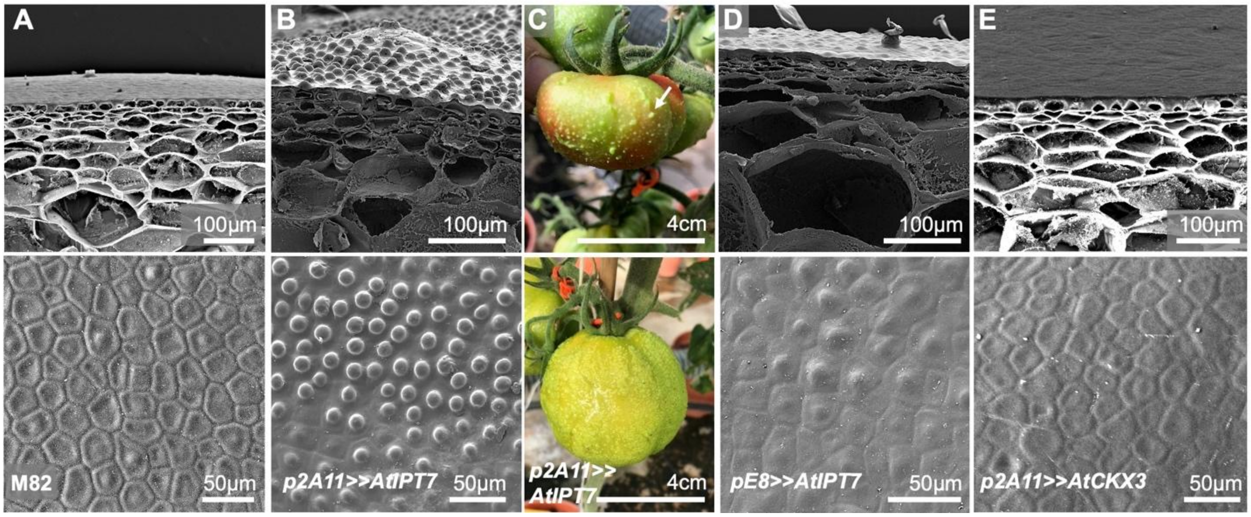


**Fig. S8. Fruit surface morphology in cytokinin-modified tomato lines.** (A, B, D, E) Scanning electron microscopy (SEM) of the fruit surface of M82 (*A*), *p2A11>>AtIPT7* (*B*), *pE8>>AtIPT7* (*D*), and *p2A11>>AtCKX3* (*E*). Top: equatorial cross-sections showing the cuticle and outer pericarp; bottom: surface (top view). M82 and *p2A11>>AtCKX3* fruits exhibit relatively smooth surface topography, whereas *p2A11>>AtIPT7* fruits display abundant microscopic surface protrusions. *pE8>>AtIPT7* fruits show an intermediate phenotype. (*C*) *p2A11>>AtIPT7* fruits displaying an extreme phenotype (~10% of fruits), in which surface protrusions and prickle-like outgrowths (white arrow) are visible to the naked eye. Images are representative of at least 10 fruits per genotype at the breaker (BR) or Turning stages. Scale bars: (A, B, D, E) 100 µm (top) and 50 µm (bottom); (*C*) 4 cm.

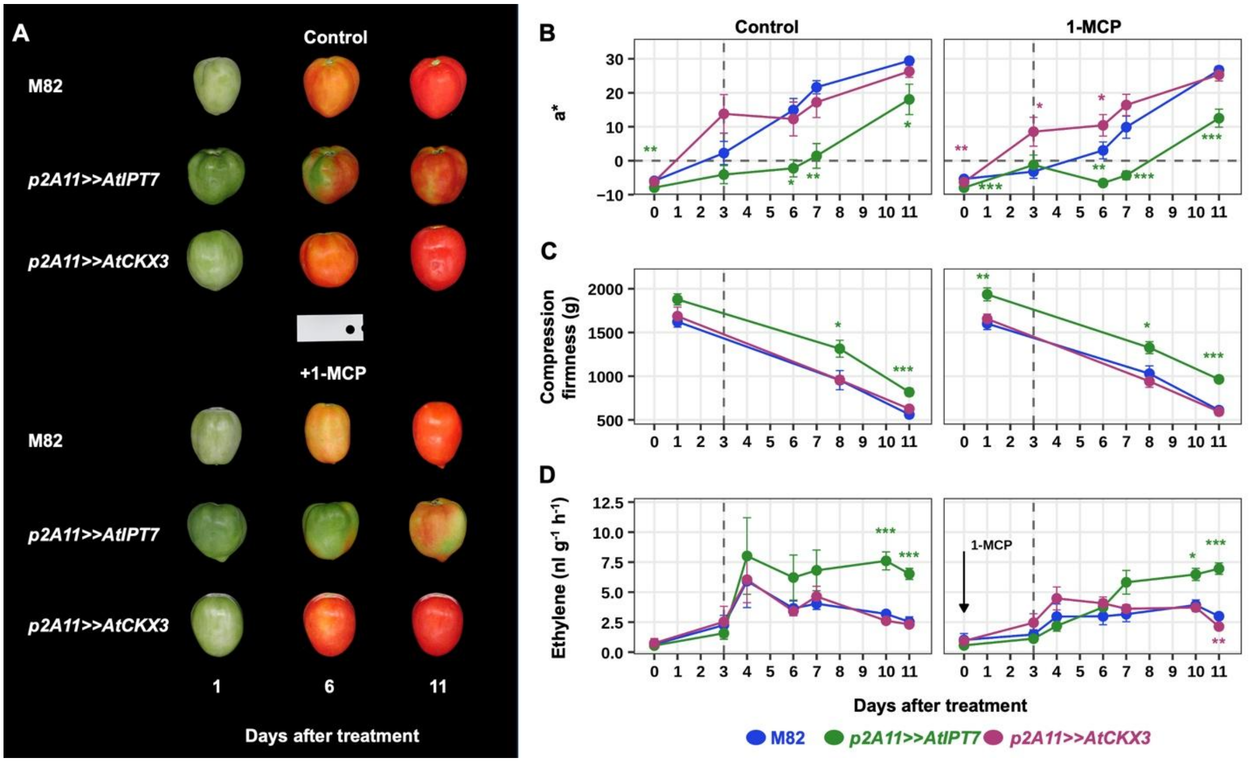


**Fig. S9. Ripening dynamics of control and 1-methylcyclopropene (1-MCP)-treated M82, p2A11>>AtIPT7 and p2A11>>AtCKX3 fruits.** (*A*) Representative fruits of M82, *p2A11>>AtIPT7* and *p2A11>>AtCKX3* harvested at the breaker (BR) stage and either untreated (top panel) or treated with 1-MCP (bottom panel), photographed 1, 6 and 11 d after the start of treatment. Scale bar = 6 cm. (B–D) Color change (b; colorimeter a*; values below 0, marked by the horizontal dashed line, correspond to green fruit, whereas values > 20 correspond to red fruit), compression firmness (*C*) and ethylene production (d; nL $g^{-1}$ FW $h^{-1}$; FW, fresh weight) of control (left) and 1-MCP-treated (right) fruits. Day 0 is the start of 1-MCP exposure (arrow); treated fruits were returned to storage on day 1. The vertical dashed line marks day 3, when the accelerated color change of *p2A11>>AtCKX3* fruits first became visible under both treatments, although the difference from M82 was significant only in 1-MCP-treated fruits. Color was measured at days 0, 3, 6, 7 and 11, firmness at days 1, 8 and 11, and ethylene at days 0, 3, 4, 6, 7, 10 and 11. Points are means ± SE of individual fruits. For a*, n = 6-7 (control) and 13-17 (1-MCP) fruits per genotype; for firmness and ethylene, n = 5-6 (control) and 11-16 (1-MCP). Blue, M82; dark green, *p2A11>>AtIPT7*; purple, *p2A11>>AtCKX3*. Asterisks in the color of each line show differences from M82 within each treatment and day (Dunnett’s test; ethylene log-transformed for testing): *, $P \leq 0.05$; **, $P \leq 0.01$; ***, $P \leq 0.001$; n.s., not significant ($P > 0.05$); non-significant differences are not indicated.

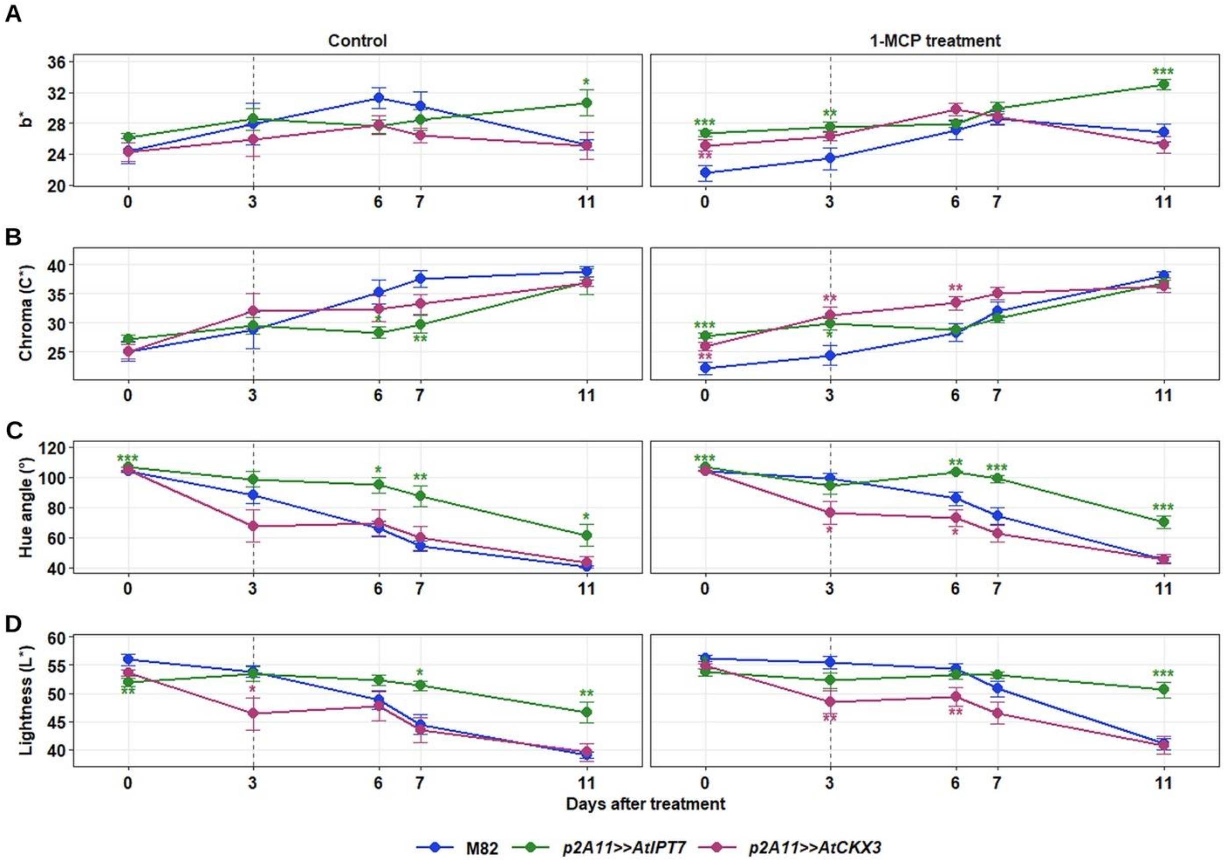



**Fig. S10. Dynamics of colorimeter measurements in control and 1-methylcyclopropene (1-MCP)-treated M82, *p2A11>>AtIPT7* and *p2A11>>AtCKX3* fruits.** Measurements were made of the fruits shown in Fig. S9, untreated (left) or treated with 1-MCP (right). (*A*) b* (blue–yellow axis; positive values indicate yellow, with higher values indicating stronger yellow). (*B*) Chroma (C*; color saturation). (*C*) Hue angle (h°; c. 100° indicates yellow-green and c. 40° red). (*D*) Lightness (L*; higher values indicate brighter fruit). Day 0 is the start of 1-MCP exposure; treated fruits were returned to storage on day 1. The dashed line marks day 3, as in Fig. S9. Measurements were taken at days 0, 3, 6, 7, and 11. Points are means ± SE of individual fruits; n = 6-7 (control) and 13-17 (1-MCP) fruits per genotype. Blue, M82; dark green, *p2A11>>AtIPT7*; purple, *p2A11>>AtCKX3*. Asterisks in the color of each line show differences from M82 within each treatment and day (Dunnett’s test): *, $P \leq 0.05$; **, $P \leq 0.01$; ***, $P \leq 0.001$; n.s., not significant ($P > 0.05$); non-significant differences are not indicated.

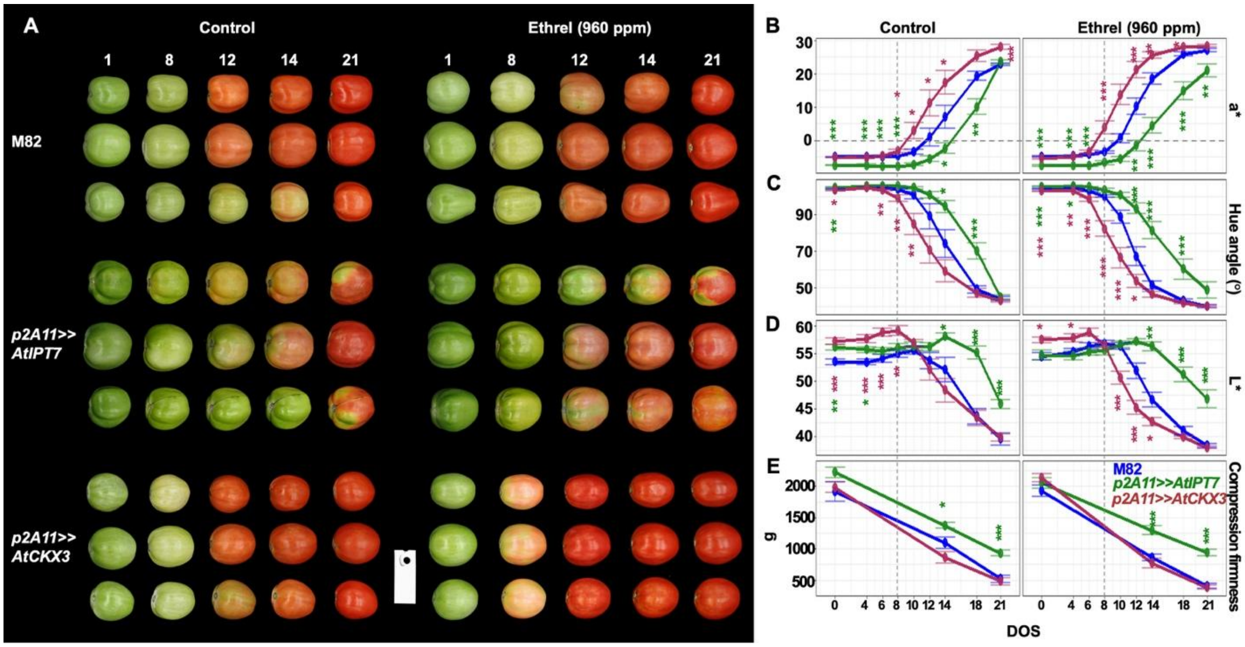


**Fig. S11. Ripening dynamics of control and ethephon-treated M82, *p2A11>>AtIPT7* and *p2A11>>AtCKX3* fruits.** (*A*) Representative fruits of M82, *p2A11>>AtIPT7* and *p2A11>>AtCKX3* harvested at mature green stage (35 days after anthesis, DAA) and either untreated (control, left) or treated with 960 ppm ethephon (Ethrel®) at harvest and again 3 and 6 d later (right). Fruits were photographed after 1, 8, 12, 14 and 21 days of storage; Scale bar = 6 cm. (B–D) Color change measured as (*B*) colorimeter a* (top; green-to-red transition),(*C*) hue angle (h°; c. 100° indicates yellow-green and c.40° red), and (*D*) lightness (L*; higher values indicate brighter fruit). (*E*) Changes in compression firmness during storage (*G*) of control (left) and ethephon-treated (right) fruits. DOS 0 is the day of harvest and first ethephon application. The horizontal dashed line marks a* = 0, the transition from green to yellow-red. The vertical dashed line marks DOS 8, when ethephon-treated *p2A11>>AtCKX3* fruits left the green range (a* > 0), while fruits of the other genotypes and all untreated fruits remained green. Color was measured at DOS 0, 4, 6, 8, 10, 12, 14, 18, and 21, and firmness at DOS 0, 14, and 21. Points are means ± SE (error bars) of individual fruits; $n$ = 8–11 (control) and 9–12 (ethephon) fruits per genotype. Blue, M82; dark green, *p2A11>>AtIPT7*; purple, *p2A11>>AtCKX3*. Asterisks in the color of each line show differences from M82 within each treatment and day (Dunnett’s test): *, $P \leq 0.05$; **, $P \leq 0.01$; ***, $P \leq 0.001$; n.s., not significant (P > 0.05); non-significant differences are not indicated.

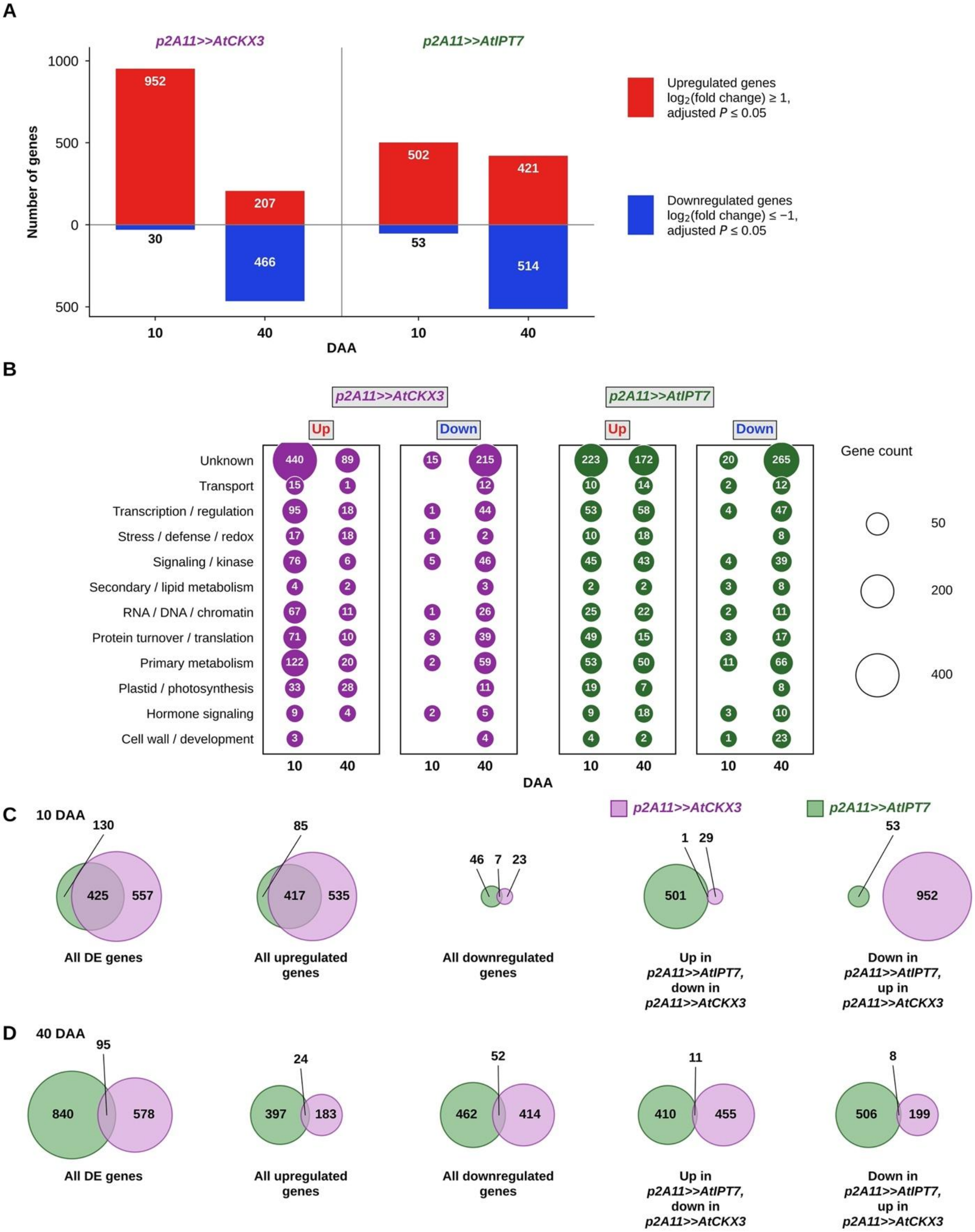

A
p2A11>>AtCKX3
p2A11>>AtIPT7
Number of genes
1000
500
0
500
952
30
207
466
502
53
421
514
10
40
10
40
DAA
Upregulated genes $\log_2$(fold change) ≥ 1, adjusted *P* ≤ 0.05
Downregulated genes $\log_2$(fold change) ≤ −1, adjusted *P* ≤ 0.05
B
p2A11>>AtCKX3
p2A11>>AtIPT7
Up
Down
Up
Down
Unknown 440 89 15 215 223 172 20 265
Transport 15 1 12 10 14 2 12
Transcription / regulation 95 18 1 44 53 58 4 47
Stress / defense / redox 17 18 1 2 10 18 8
Signaling / kinase 76 6 5 46 45 43 4 39
Secondary / lipid metabolism 4 2 3 2 2 3 8
RNA / DNA / chromatin 67 11 1 26 25 22 2 11
Protein turnover / translation 71 10 3 39 49 15 3 17
Primary metabolism 122 20 2 59 53 50 11 66
Plastid / photosynthesis 33 28 11 19 7 8
Hormone signaling 9 4 2 5 9 18 3 10
Cell wall / development 3 4 4 2 1 23
10 40 10 40 10 40 10 40
DAA
Gene count
50
200
400
C
10 DAA
p2A11>>AtCKX3
p2A11>>AtIPT7
130 425 557
All DE genes
85 417 535
All upregulated genes
46 7 23
All downregulated genes
501 1 29
Up in p2A11>>AtIPT7, down in p2A11>>AtCKX3
53 952
Down in p2A11>>AtIPT7, up in p2A11>>AtCKX3
D
40 DAA
840 95 578
All DE genes
397 24 183
All upregulated genes
462 52 414
All downregulated genes
410 11 455
Up in p2A11>>AtIPT7, down in p2A11>>AtCKX3
506 8 199
Down in p2A11>>AtIPT7, up in p2A11>>AtCKX3

**Fig. S12. Pericarp transcriptome changes in cytokinin-modified tomato fruits at 10 and 40 d after anthesis (DAA).** Differentially expressed genes (DEGs) in pericarps of *p2A11>>AtCKX3* (purple) and *p2A11>>AtIPT7* (dark green) fruits compared with M82. Data are from MARS-seq transcriptome profiling analyzed with DESeq2 ($n = 3$ biological replicates). DEGs had log2(fold change) $\geq 1$ or $\leq -1$ and a Benjamini–Hochberg-adjusted $P \leq 0.05$ (Dataset S1). (*A*) Number of upregulated (red) and downregulated (blue) genes for each genotype at each stage. (*B*) Number of upregulated (left) and downregulated (right) genes in each functional category; bubble size and the number within each bubble indicate the gene count. (C,D) Area-proportional Venn diagrams of DEGs in the two lines at 10 DAA (*C*) and 40 DAA (*D*): all DEGs, upregulated genes, downregulated genes, genes upregulated in *p2A11>>AtIPT7* and downregulated in *p2A11>>AtCKX3*, and genes downregulated in *p2A11>>AtIPT7* and upregulated in *p2A11>>AtCKX3*. Gene identities for each group are listed in Dataset S2.

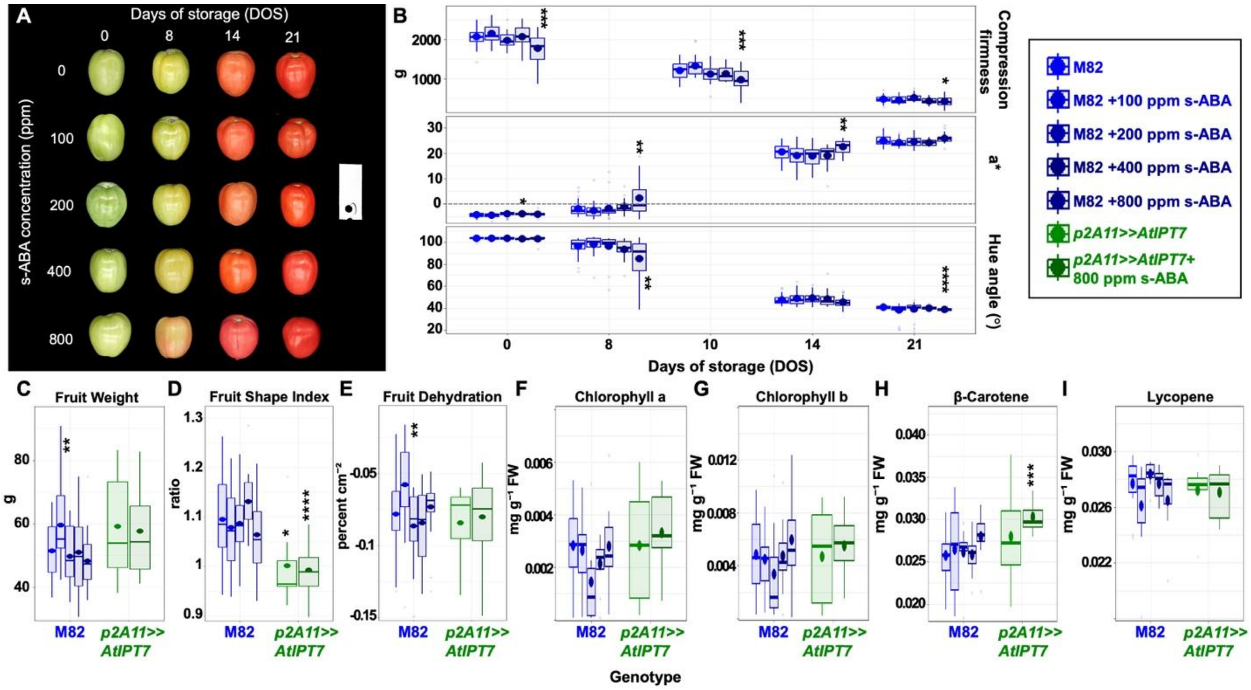


**Fig. S13. Dose-dependent effects of abscisic acid (ABA) on fruit ripening traits.** M82 fruits were treated with 0, 100, 200, 400, or 800 ppm S-ABA (ProTone SG, 20% S-ABA) between 10 and 38 d after anthesis (DAA), harvested at 40 DAA, and stored at room temperature; untreated and 800 ppm s-ABA-treated *p2A11>>AtIPT7* fruits are included for comparison. (*A*) Representative M82 fruits at harvest and after 8, 14, and 21 d of storage; rows show s-ABA concentration. Scale bar = 6 cm, (*B*) Compression firmness (top), colorimeter a* (middle; dashed line, a* = 0) and Hue angle (h, °; bottom) of M82 fruits at harvest and during storage. (C, D) Fruit weight (*C*) and shape index (*D*) at harvest. (E–I) After 21 d of storage: water loss (% fresh weight loss per $cm^2$ of fruit surface area) (*E*); chlorophyll a (*F*), chlorophyll b (*G*), β-carotene (*H*) and lycopene (*I*) contents (mg $g^{-1}$ fresh weight (FW)), measured spectrophotometrically. Shades of blue, M82 at increasing S-ABA concentrations; light green, untreated *p2A11>>AtIPT7*; dark green, *p2A11>>AtIPT7* treated with 800 ppm s-ABA. Boxes show the interquartile range (IQR) and median; whiskers extend to 1.5 × IQR, and large dots are means. Untreated M82 and *p2A11>>AtIPT7* fruits are the same controls as in Fig. 6. Asterisks show differences from untreated M82 (b–e: Dunnett’s test; f–i: Welch’s t-test; *, $P \leq 0.05$; **, $P \leq 0.01$; ***, $P \leq 0.001$); comparisons without asterisks are not significant. $n \geq 7$ fruits per genotype and treatment (pigments, $n = 7$-12).

**Table S1. LC–MS/MS gradient conditions and multiple reaction monitoring (MRM) transitions used for hormone quantification.** Mobile phase A: 0.1% formic acid in water; mobile phase B: 0.1% formic acid in acetonitrile; flow rate 0.3 ml $min^{-1}$.

| Time (min) | A (%) | B (%) |
| --- | --- | --- |
| 0 | 95 | 5 |
| 0.5 | 95 | 5 |
| 6.0 | 90 | 10 |
| 10.0 | 50 | 50 |
| 11.0 | 5 | 95 |
| 14.0 | 5 | 95 |
| 15.0 | 95 | 5 |
| 18.0 | 95 | 5 |

| Analyte | MRM transitions (*m/z*) | RT (min) | Internal standard | Internal Standard transitions (*m/z*) | IS RT (min) |
| --- | --- | --- | --- | --- | --- |
| ABA | 247 > 173; 247 > 187 | 9.68 | d6-ABA | 253 > 206; 253 > 234 | 9.65 |
| tZ | 220 > 136; 220 > 202 | 2.54 | d5-tZ | 225 > 137; 225 > 207 | 2.57 |
| tZR | 352 > 136; 352 > 220 | 5.26 | d5-tZR | 357 > 137; 357 > 225 | 5.17 |
| DHZR | 354 > 136; 354 > 222 | 5.31 | d3-DHZR | 357 > 136; 357 > 225 | 5.24 |
| iP | 204 > 69; 204 > 136 | 7.74 | d6-iP | 210 > 75; 210 > 137 | 7.69 |
| iPR | 336 > 136; 336 > | 8.55 | d6-iPR | 342 > 137; 342 > 210 | 8.52 |

| Analyte | MRM transitions (*m/z*) | RT (min) | Internal standard | Internal Standard transitions (*m/z*) | IS RT (min) |
| --- | --- | --- | --- | --- | --- |
| | 204 | | | | |

#### Dataset Legends

**Dataset S1 (separate file).** Pericarp MARS-seq differential expression (DESeq2) and expression of selected hormone and pigment pathway genes in *p2A11>>AtIPT7* and *p2A11>>AtCKX3* vs. M82 fruits at 10 and 40 d after anthesis (DAA).

**Dataset S2 (separate file).** Lists of differentially expressed genes in each overlap group of the Venn diagrams in Fig. S12.
